# A synthetic cis-regulatory grammar

**DOI:** 10.64898/2026.12.24.776527

**Authors:** Evan Mun, Emily Lin, Gaea Turman, Ronghui Zhu, Michael B. Elowitz

## Abstract

Cis-regulatory grammar allows different arrangements of DNA binding sites to specify an astonishing diversity of gene expression profiles across cell states—a requirement for multicellularity. It has remained unclear how such a grammar can arise from underlying protein interactions. To address this, we designed a fully synthetic, programmable cis-regulatory grammar based on engineered protein cofactors, multispecific binding, and higher level interactions among bound complexes. In this system, termed MultiReg, rearranging a limited set of binding sites allows predictable programming of combinatorial responses to at least four artificial transcription factors in a single cell, following quantitatively defined grammatical rules. MultiReg reveals cis-regulatory design principles, enables the design of exponentially scalable synthetic cell fate control systems, and provides a foundation for engineering synthetic multicellular systems.

## INTRODUCTION

Multicellular organisms rely on specialized cell types that are driven by diverse gene-specific expression patterns (Packer et al. 2019; Farrell et al. 2018; Soldatov et al. 2019) (**Fig. 1A**). To specify these patterns, each gene is regulated by its own unique arrangement of transcription factor (TF) binding sites. These DNA-encoded arrangements are interpreted through a flexible cis-regulatory grammar, allowing the same TFs to generate distinct functional responses at each gene, analogous to the way different arrangements of the same words can create sentences with different meanings (Jiang et al. 1992; King et al. 2020; White et al. 2016; Tokuhiro and Satou 2021; Swanson et al. 2010; Kim et al. 2022; Farley et al. 2016; Stampfel et al. 2015; Sharon et al. 2012). This natural grammar emerges from an incompletely understood network of transcriptional cofactors, chromatin-binding proteins, and other molecular components. Engineering a synthetic regulatory grammar from well-characterized components and designed interactions would reveal minimal principles sufficient to enable diverse regulatory responses, enable independent combinatorial regulation of many genes in the same cell, and provide a foundation for multicellular synthetic biology.

**Fig. 1.**
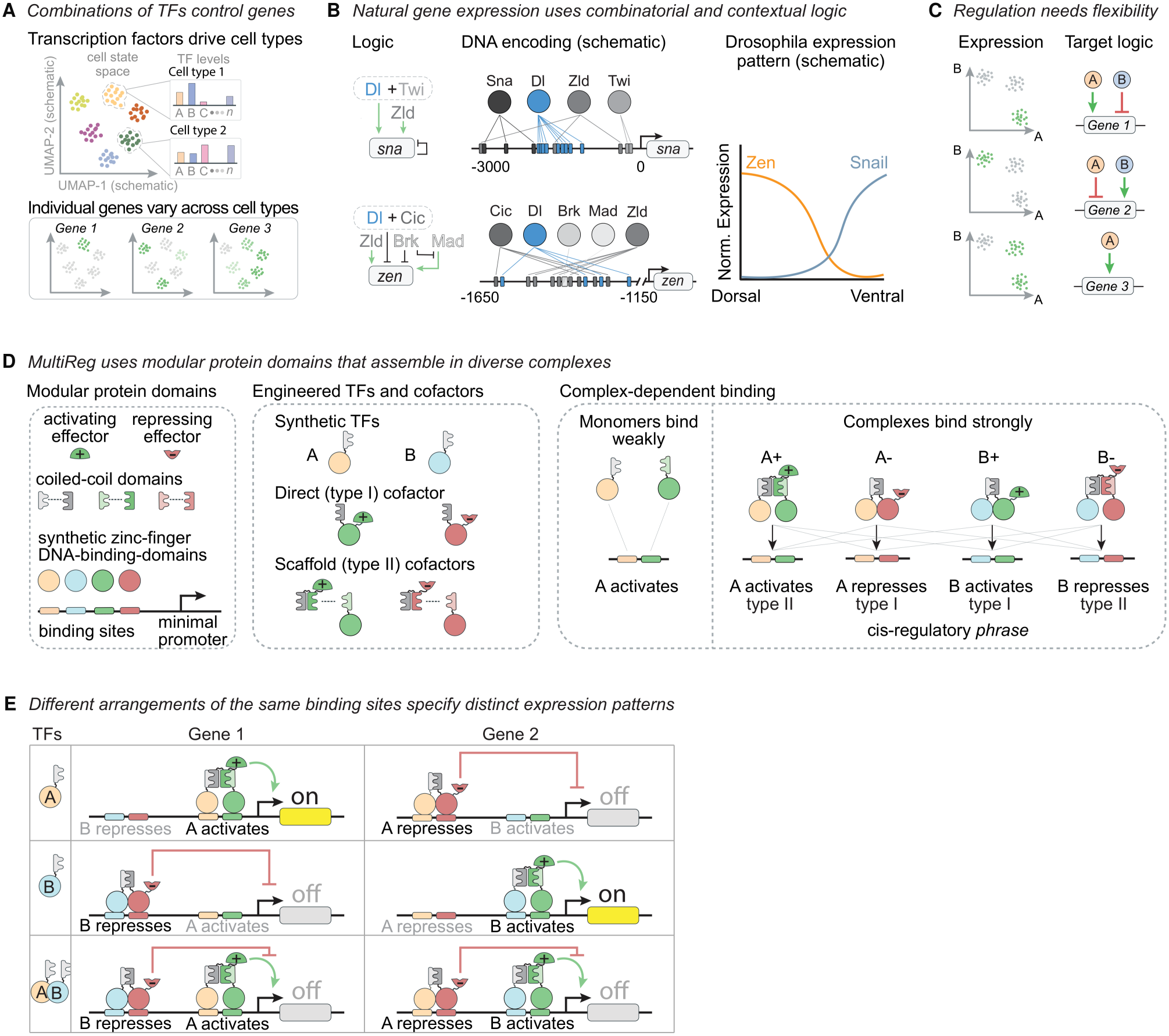
Synthetic regulatory grammars enable combinatorial and contextual cis-regulation. **(A)** Each cell type expresses a characteristic combination of transcription factors (TFs). Reading the same schematic by gene shows where each gene is expressed across cell types (Iyer and Cembrowski 2026). **(B)** In the early *Drosophila* embryo, Dorsal contributes to the activation of snail and repression of zen. Arrows and bars indicate activation and repression. Colored rectangles mark sites for the corresponding factors. At right, the schematic shows that zen and snail are biased to opposite sides of the dorsal/ventral axis during nuclear cycle 14 (Ip et al. 1992; Papagianni et al. 2018; Reeves et al. 2012). **(C)** Three target genes illustrate the design problem. Gene 1 responds to A alone, gene 2 to B alone, and gene 3 whenever A is present, including the A+B state. Genes 1 and 2 require opposite regulatory signs from TFs A and B. Because the third pattern requires A to remain active in the presence of B, global inhibition of A by B would disrupt this pattern. MultiReg encodes cross-repression at the DNA level for each gene. **(D)** In MultiReg, an input TF recognizes one half of a composite binding site. The neighboring site recruits an activating or a repressing cofactor. Both the direct and scaffolded cofactor designs can produce complexes that read distinct regulatory phrases, “A activates,” “A represses,” “B activates” and “B represses.” **(E)** Combining “A activates” with “B represses” gives one promoter its response pattern. Exchanging the two input sites gives the other promoter the reciprocal pattern. Rows show the same three input states for both promoters.

Previous work has attempted to program gene regulatory sequences from two opposite directions. First, synthetic toolkits based on orthogonal TFs (Keung et al. 2014; Khalil et al. 2012; Bashor et al. 2019; Donahue et al. 2020) have enabled the programming of combinatorial responses by “hard-wiring” specific interactions among the TFs themselves. However, this approach is not flexible enough to allow programming of many distinct responses to the same inputs at different genes in the same cell. Second, computational and deep learning models trained on random (de Boer et al. 2020; Sharon et al. 2012) or natural (de Almeida et al. 2024; Gosai et al. 2024) sequence variation have enabled the design of regulatory sequences that selectively drive expression in a desired cell type. However, because these models learn from the specific combinations of TFs present in the cell states on which they are trained, their ability to predict responses to novel combinations of endogenous or synthetic TFs remains uncertain. Thus, existing approaches do not provide the type of programmable grammar that is needed to enable one to flexibly program many synthetic genes to respond in different ways to various TF expression states.

Natural systems solve this design tension through contextual regulation (Yuh et al. 1998; Small et al. 1992; Arnosti et al. 1996; Barr et al. 2017), in which the same transcription factors take on gene-specific roles based on interactions with other proteins and cofactors. For example, in Drosophila, Dorsal acts as an activator at the snail locus (Ip et al. 1992), but also pairs with Capicua to act as a co-repressor of zen (Jiang et al. 1993; Papagianni et al. 2018) (**Fig. 1B**). Such contextuality allows distinct regulatory patterns to coexist in a single cell even when they require the same TFs to play opposing roles (**Fig. 1C**). However, even in well-characterized natural genes, we lack a clear view of the molecular components and interactions that support contextuality (Zabidi et al. 2015; Stampfel et al. 2015; Bothma et al. 2015; Karollus et al. 2023). As a result, it remains unclear what set of components and principles would be collectively sufficient to produce a flexible cis-regulatory grammar.

## RESULTS

Engineering a programmable cis-regulatory grammar poses three interrelated challenges. First, one must design a set of molecular components whose interactions enable contextual regulation. Second, one must determine how these interactions give rise to quantitative rules relating the arrangement of binding sites to gene expression. Third, one must demonstrate that these components and rules are collectively sufficient to program a broad range of expression patterns within a single cell. Different molecular implementations could give rise to distinct grammars, each with its own capabilities and limitations.

Here, we present MultiReg, a de novo designed cis-regulatory grammar inspired by principles observed in natural systems. MultiReg is inherently contextual. It allows the identity of a TF input and its effect on gene expression to be independently encoded at the DNA level through composite binding site “phrases”. For example, pairing a binding site for a TF labeled “A” with a site for the activating cofactor encodes an “A activates” response, while pairing the same A binding site with a repressing cofactor site encodes “A represses.” These binding site phrases activate or repress gene expression through the specific recognition of matching TF+cofactor complexes, with incomplete or partially mismatched complexes having minimal effect (**Fig. 1D**). Such phrases can be combined into more complex expressions, such as “A activates, B represses,” as well as its opposite “B activates, A represses,” generated with different arrangements of the same binding sites (**Fig. 1E**). Critically, this framework scales to multiple input TFs and effectors, allowing sequence-based programming of higher order combinatorial responses, and provides a foundation for de novo design of entire cell fate control systems.

### Engineered cofactors enable the design of contextual regulatory phrases

In MultiReg, the basic unit of regulation is a composite binding site that recruits a complex containing an input transcription factor and an effector cofactor. To implement this experimentally, we started with engineered transcription factors based on zinc finger DNA binding domains that recognize ∼9bp sites (Khalil et al. 2012; Bashor et al. 2019) with weak affinity. These state-defining transcription factors serve as inputs that lack effector domains and therefore do not affect transcription on their own. Effector domains, such as activators and repressors, are carried by two types of constitutively expressed synthetic cofactors. These cofactors bind to the transcription factors through specific and orthogonal coiled-coil heterodimerization domains (Lebar et al. 2020), forming a variety of input-effector complexes. Critically, this architecture requires that incomplete or partially mismatched complexes bind with insufficient affinity to regulate a given composite binding site.

We focused on two complementary cofactor architectures that could produce contextual regulation (**Fig. 2A**). The first design was inspired by regulators such as FOS-JUN (Abate et al. 1990) and MYC-MAX (Nair and Burley 2003; Hu et al. 2005), which use adjacent binding and direct protein-protein interactions to bind cooperatively. It consists of two components, a TF and a cofactor, that bind cooperatively to a composite binding site (**Fig. 2A**, upper left). We termed this the direct, or type I, design. The second design was inspired by factors like LMO2, which scaffold the DNA binding of GATA1 with TAL1/E2A (Wilkinson-White et al. 2011; Wadman et al. 1997). In this design, we split the cofactor into a “scaffold” that binds the input TF and carries the effector, and a DNA-binding protein that links the scaffold to a specific DNA binding site through an effector-specific coiled coil (**Fig. 2A**, upper right). We termed this the scaffolded, or type II, design.

**Fig. 2.**
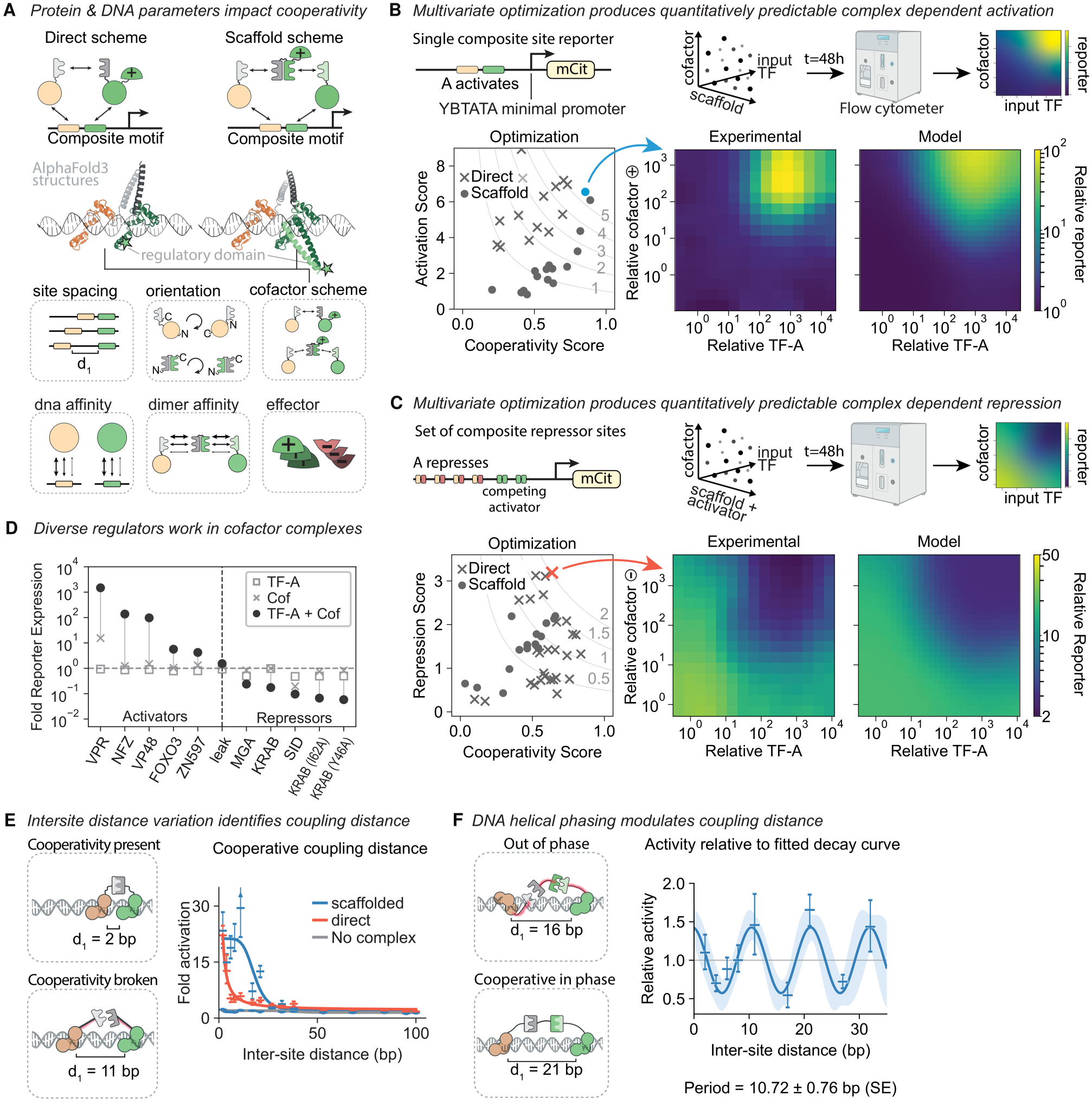
MultiReg cofactors enable the design of contextual regulatory motifs. **(A)** In the direct design, the DNA-binding cofactor carries the effector. In the scaffolded design, a third protein helps assemble the complex. The AlphaFold 3 views show predicted arrangements of the binding domains on DNA. The screen varied site spacing, domain order, DNA-binding and dimerization affinities, cofactor design and effector domain. **(B, C)** Construct designs are scored for activation/repression and cooperativity based on reporter expression when exposed to a range of input and cofactor levels. Schematics show binding site designs. A single composite site reported activation **(B)**. A separate reporter with both repressive composite binding sites and an orthogonal activator region was used to measure repression **(C)**. Crosses denote direct design outcomes and circles denote scaffolded design outcomes. Scoring breakdown is explained in **Methods** and **Fig. S1A, B**. For each highlighted design, adjacent heatmaps compare measured reporter expression with the model prediction. The small maps in the assay diagrams are schematic. **(D)** Exchanging the effector changed the magnitude and sign of regulation. Symbols show relative reporter expression with one or both of the protein components in a direct cofactor design. The two ZNF10 KRAB variants are KRAB (I62A) and KRAB (Y46A). **(E)** Spacing determines the ability of two adjacent binding sites to cooperatively bind TF-cofactor complexes (schematic, left). Systematic scanning of intersite spacing revealed distinct length scales for the direct (type I, scarlet) and scaffolded (type II, blue) cofactor designs. **(F)** The fitted Hill curve for scaffolded designs in **(E)** gives the reference activity. Each point shows the measured activity divided by the fitted activity at that spacing. The fitted oscillation has a fractional amplitude of 0.427 and a period of 10.72 ± 0.76 bp (estimate ± SE, see **Methods**).

The effectiveness of each design depends on multiple parameters, including intersite spacing, DNA-binding affinity, protein heterodimerization affinity, protein orientation, and the choice of effector domain (**Fig. 2A**, lower). To optimize the designs, we systematically analyzed the impact of each of these parameters, using a reporter gene assay. The reporter construct possessed a cis-regulatory region consisting of a single composite binding site positioned within motif depleted spacers upstream of a minimal YB-TATA promoter (Ede et al. 2016; Hansen et al. 2014) (**Fig. 2B**, left). We co-transfected the reporter with different combinations of TFs and cofactors. All protein expression constructs possessed a co-transcribed fluorescent protein allowing quantification of expression level (Lee et al. 2019). Transient polytransfection of these components and the reporter allowed their concentrations to be independently varied and quantified in a single experiment (Gam et al. 2019). Constructs were scored based on their normalized reporter expression in the presence of all components (activation score) and for their lack of expression in the absence of any single component (cooperativity score) (**Fig. S1A**).

For activation, both the direct (type I) and scaffolded (type II) designs were effective, with 10 of the 32 designs analyzed exhibiting >10 fold activation and >0.5 normalized cooperativity (**Fig. 2B, S1C**). In general, the direct type I design produced a higher activation score, while the scaffolded type II designs exhibited a higher cooperativity score. Both designs were sensitive to intersite spacing between binding sites in each composite pair (Kim et al. 2024; Xie et al. 2025). For example, reducing intersite spacing from 16-bp to 2-bp increased activation by ∼10-fold without varying any other design elements (**Fig. S1C**, ranks 11 and 1). Both designs also had a type-dependent sensitivity to domain organization within the DNA binding factors. Designs that ensured spatial proximity of coiled-coils with their binding partners exhibited greater absolute activation and cooperativity scores (**Fig. S2A, B**). Based on these and other results (**Fig. S2D**, upper right), we selected a type II activating cofactor incorporating the NFZ activation domain (Tycko et al. 2025) and optimally oriented protein domains, which produced 118-fold activation with <3-fold activation in the absence of any component (**Fig. S2D**, upper right).

To quantify repression, each reporter included a group of four specialized activating binding sites upstream of the core promoter to provide a baseline level of activation against which repressor activity could be measured, reflecting the role of repression in the context of combinatorial regulation (Kim et al. 2022; Gray and Levine 1996) (**Fig. 2C** schematic, **S3B**; **Methods**). Repression was assayed using four composite repressor motifs upstream of both the activator sites and the core promoter (**Fig. 2C**, schematic). Finally, we scored constructs based on the fold decrease in reporter expression relative to expression with only the activator present (repression score) and the difference between repression with all components compared to any one missing (cooperativity score) (**S1B**).

The best repressor designs used the same spacing and protein orientations as the best activating designs, reflecting the shared protein binding mechanism (**Fig. 2C, S1C, S2B**). In contrast to the activating cofactors, repressing cofactors generally performed better with the direct type I design rather than the scaffolded type II design. Based on these results, we selected the direct (type I) repressing cofactor, with a KRAB effector domain for the core MultiReg system. These results thus established the core components and binding site arrangement for activation and repression.

MultiReg’s combinatorial design, in which each TF can potentially bind with each cofactor, requires that composite binding sites selectively bind to TF-cofactor complexes that match the complete multi-site phrase. To evaluate this selectivity, we measured reporter expression of a single composite binding site (e.g. *B-activates*) when transfected with the components for all possible cryptic binding complexes (e.g. A + activator cofactor, B + repressor cofactor, etc.). Critically, both type I and type II designs exhibited minimal activity from these cryptic binding complexes (**Fig. S2C,D**). We further compared the regulatory ranges produced by a variety of synthetic and natural effector domains in the context of the direct type I cofactor (Tycko et al. 2020; Tycko et al. 2025; Chavez et al. 2015; Ayer et al. 1996; Margolin et al. 1994; Wilson et al. 2024). The cofactor was broadly compatible with all 10 activating and repressing domains measured, spanning a wide range of activation and repression strengths (**Fig. 2D**). This result supports the viability of co-expressing multiple cofactors with tunable effector behaviors.

To represent these interactions, we developed a mathematical model that would predict how an arbitrary configuration of binding sites would respond to an arbitrary set of input TFs. The model is based on previously described equilibrium statistical mechanical frameworks which enumerate the free energies of each binding configuration (**Fig. S5A**) (Buchler et al. 2003; Bintu et al. 2005; Bashor et al. 2019; Ackers et al. 1982). We extended this framework to account for input-cofactor complexes and binding of complexes to composite sites through cooperative tethering (**Supplementary Text**). The resulting model reproduced the experimentally observed binding pattern of MultiReg’s scaffolded type II activating complex (**Fig. 2B**, right) and direct type I repressor complex (**Fig. 2C**, right), and was further validated below.

### Individual phrases are defined by coupling distance and helical phasing

Achieving more complex regulatory configurations requires combining many composite binding sites in the same cis-regulatory region. To optimize the density of binding sites, it is essential to know the minimum “coupling distance” required to prevent adjacent composite binding sites from interfering with one another (**Fig. S2F**). We therefore systematically varied the intersite spacing between an input TF and cofactor binding site over a 100-base range for both the direct (type I) and scaffolded (type II) cofactor designs. With the direct design, activity declined almost completely within 6 bp (**Fig. 2E**). By contrast, the scaffolded design retained full expression out to at least 11 bp, dropping below 10% activity at ∼26 bp. Extending the flexible linkers between protein domains increased the coupling distance but reduced binding cooperativity (**Fig. S2E**). These effects were captured in the mathematical model using a cooperative tethering mechanism (**Fig. S5A**, Supplementary text). Cooperative binding has been shown to depend on whether two sites lie on the same face of the DNA helix (Swank et al. 2019; Hochschild and Ptashne 1986).

To investigate this effect, we examined the activity of individual intersite spacings relative to the average fitted coupling efficiency predicted at that distance. Fitting an oscillatory displacement to these data identified a 10.72 ± 0.76 bp period modulating the monotonic decline in activity of the binding site designs, consistent with the 10.5 bp period of the DNA helix. Binding site phrases that had in-phase intersite distances (2, 11, and 21 bp) performed ∼50% better than the fitted response curve, while out of phase intersite distances (6, 17, and 27 bp) performed ∼50% worse than the average response curve (**Fig. 2F**). This observation provides a pair of design guidelines: The intersite distance within a single phrase should be 2bp, while independent composite binding sites should be spaced out of helical phase and at least 16bp or 26bp apart for the type I and type II designs, respectively.

Taken together, these results provide engineered components for programming the elementary single-input phrases (*A activates*, *B represses*, etc.) of the MultiReg grammar. They also define design rules for spacing adjacent composite binding sites within the same sequence, and reveal tradeoffs between the type I and type II cofactor designs. Direct binding with the type I cofactor was cooperative across a wider range of effector domains, particularly repressors, and provided a shorter coupling distance for dense packing of many composite motifs. By contrast, the scaffolded type II design minimized partial-complex activation, provided more nodes for protein level modulation, and enabled analog control of motif cooperativity through coupling distance.

### Quantifying combinatorial grammar rules

Programming combinatorial responses to multiple TFs requires understanding how activator and repressor complexes interact based on their positions, copy numbers, and relative ordering (Donahue et al. 2020; Khalil et al. 2012; Kabaria et al. 2026; Crocker et al. 2016; Kim et al. 2022). We systematically varied the absolute and relative positions of binding sites, along with the number of tandem repeats in reporter constructs and quantitatively analyzed their responses to relevant TFs (**Fig. 3A–D** and **fig. S3I**).

**Fig. 3.**
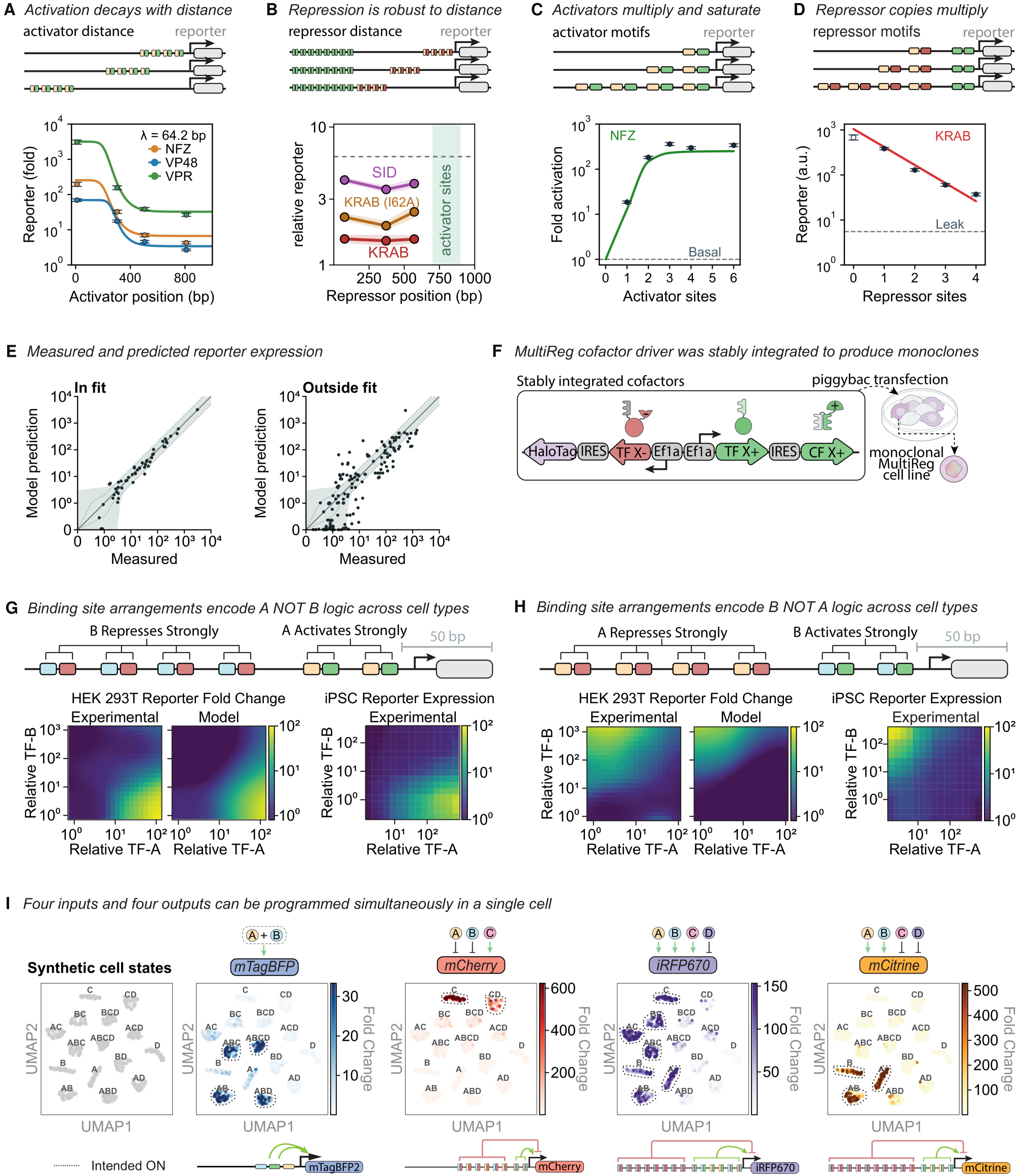
A quantitative regulatory grammar allows programming of combinatorial expression. **(A)** Activation by direct cofactor designs using NFZ, VP48 and VPR is shown as a function of the most proximal binding site’s distance from the core promoter. Points show measurements with 95% bootstrap confidence intervals. The model curves share a fitted decay length of 64.2 bp. **(B)** Repression by direct cofactor designs using KRAB, KRAB (I62A) and SID is shown as a function of binding site position relative to the core promoter. Lines connect measured points. Shading shows 95% confidence intervals from bootstrapping individual cells within wells, using a shared basal control. The dashed line marks unrepressed expression. **(C)** Activation relative to leak expression by a scaffolding cofactor design carrying NFZ in cells transfected with all components is plotted as a function of the number of activator sites. Points show measurements with bootstrapped 95% confidence ranges. Curve shows model fit predictions of activation. **(D)** Expression of a basally activated reporter when repressed by an increasing number of composite repressor motifs. Filled points are measurements with bootstrapped 95% confidence ranges. The 0 repressor point is an estimate. Model fit is shown with the red curve. The dashed line shows “leak” expression level. **(E)** Measured and predicted reporter expression for 51 responses used to fit the model (left) and 156 responses from separate reporter wells excluded from this fit (right). The diagonal marks equality. The dotted boundaries mark twofold agreement. To account for low expression near background, the shaded region includes responses within twofold or within three reporter units of the prediction. **(F)** Schematic depiction of the MultiReg divergent promoter driving cofactor expression. Transfected cells were sorted for high HaloTag expression 10 days post transfection and expanded as monoclone candidates. **(G, H)** Heatmaps show smoothed expression of engineered reporters as the levels of the two input TFs vary. HEK293T cells stably expressed the cofactors. In **(G)**, two proximal activating motifs and four distal repressing motifs encode “A activates, B represses.” In **(H)**, exchanging the input specificities encodes “B activates, A represses.” Each set shows the HEK293T measurement, the model prediction for HEK293T cells and an independent measurement in induced pluripotent stem cells (iPSCs). The cell types have separate reporter scales. **(I)** Four TF inputs and four fluorescent reporters were measured in the same HEK293T cells. Each dot is one cell. The same single cells are depicted in the UMAP for each reporter, with clustering calculated using the four input TFs. Dashed outlines mark the intended ON states.

The potency of activation domains decayed exponentially with distance from the core promoter (**Fig. 3A**). We observed this trend in both transient and stable reporters (**Fig. S4B,C**) across three distinct activation domains, despite each effector having a unique maximum and minimum expression. In contrast, repressor domains maintained a constant potency over hundreds of bases (Lensch et al. 2022; Groner et al. 2010) (**Fig. 3B**). When recruited in combination, a *relative* positional effect emerged. Repressors were ∼3-fold more effective when placed between the activator and the core promoter (**Fig. S3C**). Both activators and repressors demonstrated a multiplicative increase in efficacy when introducing additional tandem copies of the composite binding site in the cis-regulatory region, with activators reaching a clear saturation point (**Fig. 3C,D**). Together, these results defined the dependence of regulation on absolute and relative binding site position.

The statistical mechanical model was able to fit these results (**Fig. 2B-C**, **3A,C,D**, **3G-H, S2C-D**) when we incorporated an empirical position-dependent decay coefficient of the form e^-d/λ^ into the activation term, with fitted decay constant λ=64.2 bp (**Fig. 3A** curve fit, **Supplementary Text**). With this modification, 92% (47/51) of measured responses were close to their predicted value (**Fig. 3E**, **Methods**). This positional decay of activity restricts the encoding space for cis-activation, but also provides a continuous analog tuning mechanism. The model also accounted for the observed multiplicative interactions among multiple regulators of the same type and the ratiometric interaction between activators and repressors (**Fig. S3F,G,I**). Together, these results provide quantitative grammatical rules for programming combinatorial response functions (**Supplementary Text**).

### Programming combinatorial responses

To test the MultiReg grammar, we sought to express two distinct, and opposite, combinatorial responses using different arrangements of the same binding sites (**Fig. 1E**). To enable this test, we stably integrated a single construct expressing the pair of activating cofactors, the repressing cofactor, and a fluorescent marker in HEK293T cells (**Fig. 3F**, **Methods**). Next, we designed two constructs containing two proximal activating and four distal repressing composite binding sites in opposite configurations (**Fig. 3G,H**). As predicted, the two constructs exhibited reciprocal responses to the input TFs, each activated by one factor and repressed by the other (**Fig. 3G,H**). These responses were preserved when the constructs were also stably integrated in HEK293T cells or analyzed in a distinct cell line, hiPSCs (**Fig. 3G,H** (*right*), **Fig. S4D**). Together, these results realize the core grammatical goal of achieving contextual, combinatorial regulation from binding site arrangement alone. They also show that MultiReg can operate in both transient and stable contexts and is portable to other cell types.

Natural cis-regulatory sites commonly respond to four or more transcription factors simultaneously, requiring regulatory logic to be scalable (Junion et al. 2012; Kim et al. 2008). We therefore designed and constructed cis-regulatory regions implementing various higher order combinatorial responses to combinations of up to four different TFs, and evaluated them simultaneously in the same single cells. Remarkably, each construct produced its predicted expression pattern across all 15 non-zero binary combinations of input TFs (**Fig. 3I**).

These data also provided an independent (held-out) dataset for benchmarking the predictive model with higher order combinatorial designs (**Fig. 3I, S3G, 4B,C, S5C, S6A**). Model predictions correlated with experimental data across 156 responses that were not present in the fitted dataset (**Fig. 3E**, right, Spearman’s ρ = 0.88). The most common prediction failures involved overestimation of activation by 6 or more simultaneously recruited activators, which could be corrected using a secondary adjusted fit including additional data points (**Fig. S5D**, **Supplementary Text**). Taken together, these results demonstrate that MultiReg generates a scalable grammar in which contextual phrases can be composed to allow predictive, quantitative, model-based programming of combinatorial cis-regulatory responses.

### Unconventional motif arrangements expand expressivity

Even when simplifying combinatorial responses to boolean input functions, the number of possible combinatorial responses scales super-exponentially with the number of inputs, *n*, as 2^2ⁿ^. (Each of the 2*^n^* binary input vectors can be assigned either an on or an off output state; see **Methods**). Past strategies (Ausländer et al. 2012; Wilson et al. 2024; Donahue et al. 2020; Bashor et al. 2019; Khalil et al. 2012; Keung et al. 2014; Farzadfard et al. 2013) lacked the contextuality to contend with this scaling across many individual genes in a single cell. As a result, it has been unclear whether a grammar based on a few protein components could access a substantial fraction of this multi-input logic space. With this in mind, we identified three regulatory capabilities that collectively expand the number of accessible four-input functions by >500-fold (**Fig. 4A**): (1) basal activation in the absence of any input, (2) conjunctive thresholding (AND-like logic), and (3) the ability to compute linearly inseparable functions.

**Fig. 4.**
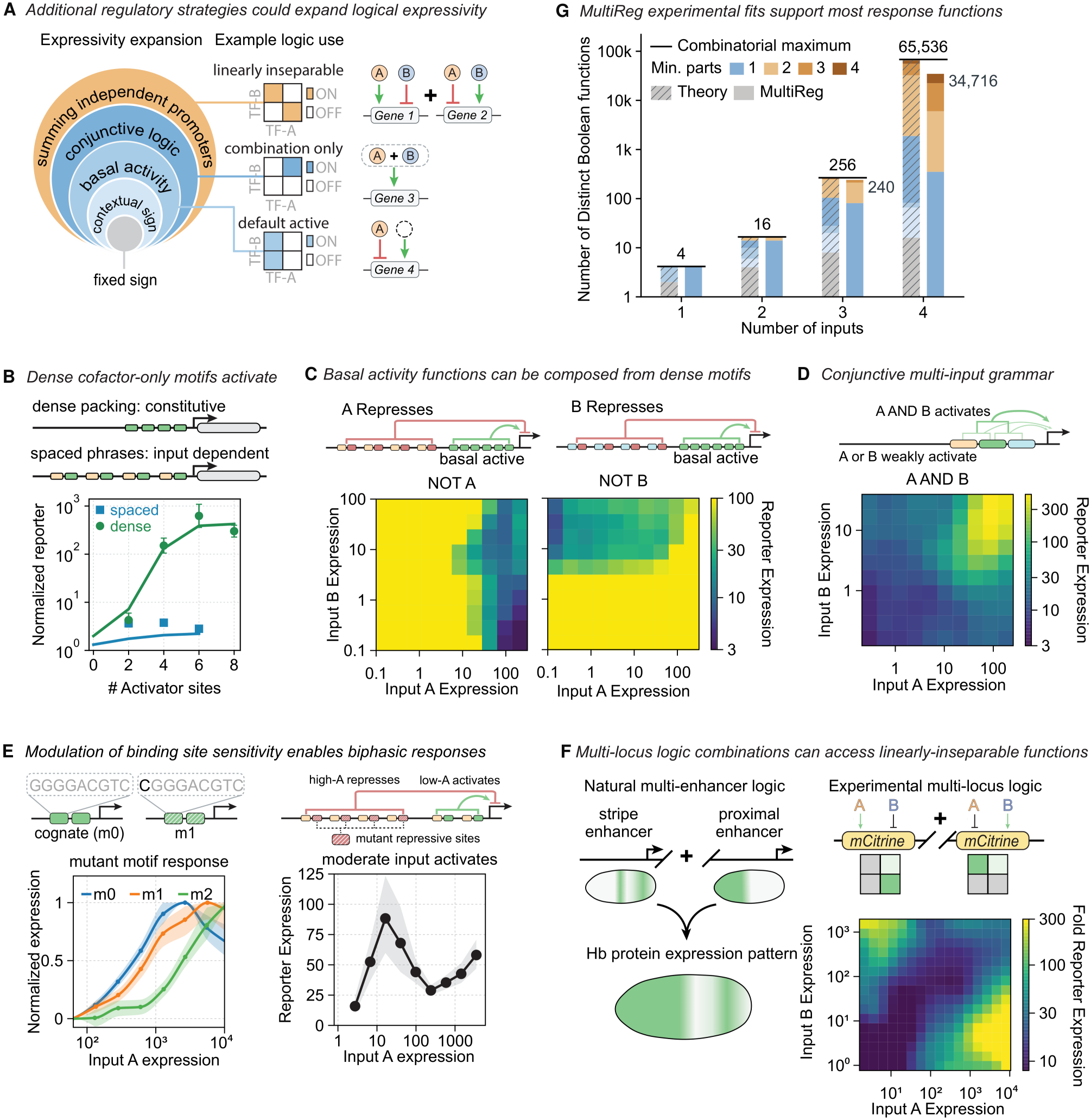
Unconventional motif arrangements expand combinatorial expressivity. **(A)** A diagram illustrates an expanding set of combinatorial regulatory capabilities. Two-input examples highlight specific response functions enabled by each principle. The hatched bars in **(G)** count the distinct Boolean functions accessible to idealized signed linear-threshold promoters, alone or combined by OR. **(B)** Closely packed activating-cofactor sites drive expression without the input TF. Points compare dense cofactor sites with activating motifs spaced within standard composite sites. The curves show model predictions for both binding site arrangements. The model was fit without the dense-site measurements. **(C)** Smoothened two-input heatmaps show expression for designed reporters with sites that recruit a repressor to a basally active promoter to produce NOT A and NOT B responses. **(D)** Smoothened two-input heatmaps showing expression for a designed reporter with sites for A and B flanking a single activator site. The AND-like response gives stronger expression with both inputs than with either alone. **(E)** The cognate site (m0) and two single-base variants (m1, m2) respond over different ranges of input A. Each curve at left is scaled so that its first displayed response is 0 and its peak is 1. Combining proximal activating sites with distal variant repressor sites produces a reporter that peaks at intermediate A (right). The black curve summarizes binned reporter expression. Shading shows 95% confidence intervals from bootstrapping cells within each bin. **(F)** The Drosophila hunchback schematic illustrates how two enhancers contribute to a common expression pattern (Bothma et al. 2015; Perry et al. 2012). In the synthetic experiment, A NOT B and B NOT A promoters drive the same fluorescent output in the same cells. Output is high with either input alone and low when both are present, giving an XOR (exclusive OR) response. **(G)** Paired bars show the number of distinct Boolean functions accessible for each number of inputs. Black horizontal lines mark the combinatorial maxima. In each left bar (hatched), stacked bands show the gain from adding each principle in **(A)** to those below it. Each right bar (solid) shows the number of functions accessible to MultiReg using an earlier fit of the model (90 bp) and its expanded model. The enumeration allowed up to two-way AND and combinations of up to four parts by OR. Blue denotes functions accessible with one part. Shades of orange denote functions requiring a minimum of two, three or four parts. See **Methods** and **Table 1** in the **Supplementary Text**.

First, basal activation is necessary to access functions that require activity with no inputs present. Recent publications have emphasized that activators are capable of stabilizing the binding of other activators through direct or epigenetic effects (Miller and Widom 2003; Trojanowski et al. 2022; Abidi et al. 2026; Singh et al. 2021; Doughty et al. 2024). In the MultiReg model, such an effect emerges from many densely spaced activation cofactor domains, which collectively convert rare binding events into strong activation. Experimental reporters with dense cofactor-only repeats reproduced the predicted ultrasensitive increase in activation, with 4 dense motifs activating ∼40-fold over 4 spaced phrases (**Fig. 4B**). This effect was not observed with dense repeats of repressing cofactor sites, suggesting that the mechanism is indeed tied to specific interactions among activation domains (**Fig. S6A**). This basal activation strategy enabled previously inaccessible repressive responses, such as NOT-A and NOT-B (**Fig. 4C**).

Second, we sought mechanisms to implement conjunctive, AND-like, functions. The most effective design used a three-part composite binding site for which two distinct input motifs flanked a single activating effector motif (**Fig. 4D**). Reporter expression was 8x higher with both inputs present compared to either input alone. This conjunctive effect exceeded predictions from the model, possibly due to nonspecific TF-TF interactions that stabilize adjacent bound activators (Trojanowski et al. 2022).

Third, we designed strategies to produce single and multi-input linearly inseparable functions (Martinez-Corral et al. 2025; Dodd et al. 2004; Kaplan et al. 2008; Greber and Fussenegger 2010; Kelley et al. 2003). To achieve non-monotonic responses, we combined high-affinity activating binding sites and mutated low affinity repressing sites responding to the same input TF (**Fig. 4E**) (Lam et al. 2008; Lim et al. 2024). In this construct, a secondary inflection point occurs when the input TF concentration strongly exceeds that of the repressive cofactor, relieving repression (**Methods**). To capture linearly inseparable multi-input functions, we were inspired by native multi-enhancer logic observed in *Drosophila* (Perry et al. 2012; Bothma et al. 2015) and previously theorized synthetic strategies (Buchler et al. 2003; Ausländer et al. 2012). We decomposed the overall response into multiple transcription units expressing copies of the same output gene. Thus, experimentally combining A NOT B and B NOT A reporters in a single cell produced a functional XOR response pattern, activating strongly in the presence of A or B alone but remaining inactive when both were present (**Fig. 4F**).

Incorporating these additional capabilities into the model allowed us to quantify MultiReg’s predicted coverage of all binary functions up to four inputs. Functions were considered accessible if all “intended on” states were expressed at least 5-fold more than all “intended off” states. MultiReg’s fitted model was able to design regulatory regions that solve 34,716 of the 65,536 four-input functions when allowing multi-construct composition. The remaining inaccessible functions were those that required AND-like activation of three or more inputs (**Fig. 4G**). Together these results demonstrate that a remarkably expressive cis-regulatory grammar can emerge from a small set of designed components that leverage core features of molecular interactions and underlying transcriptional mechanisms.

### MultiReg enables the design of scalable cell fate control systems

Multicellular organisms use cell fate control programs such as binary fate trees (Hudson et al. 2013; Soldatov et al. 2019; Mello et al. 1994; Loh et al. 2016; Valencia and Peter 2024) and temporal competence progressions (Cepko 2014; Elliott et al. 2008; Mattar et al. 2015). These programs emerge from transcriptional feedback circuits that generate stable attractor states and specify signal-dependent transitions between those states. Previous work showed that positive autoregulation and protein-level competition are sufficient to generate scalable sets of attractors (Zhu et al. 2022). However, controlling transitions between cell states requires selective expression of TFs in response to specific TF combinations and external signals.

To test whether the MultiReg grammar could support the multistable attractor states that such programs require, we first modeled a minimal circuit based on two positive autoregulatory TFs, similar to a previous design (Zhu et al. 2022) but implemented with the MultiReg grammar (**Fig. 5A**, **Methods**). The model indicated that 4-6 pairs of composite activating binding sites would allow each TF to be stably expressed at either a low or high level, generating 4 attractor states from two inputs. To implement this design experimentally, we constructed expression cassettes, incorporating trimethoprim (TMP)-inducible DHFR degrons (Iwamoto et al. 2010) into the TFs for external regulation. We then stably integrated them in monoclonal MultiReg cells (**Fig. 5B**, left). Fluorescent reporters co-expressed with each TF allowed selection of clones in which all four attractor states were individually stable upon 7-day induction (**Fig. 5B**, right). Because the same TFs that maintain these attractors also serve as inputs to the grammar, downstream cis-regulatory regions can be designed to express in any desired combination of states. Using the model, we designed five cis-regulatory regions that respond to one or both TFs, and verified that they were expressed in the predicted cell states (**Fig. 5C, S7A**, **Supplementary Text**). Together, these results show that MultiReg can implement a multistable system and allow programmable expression in desired cell state combinations.

**Fig. 5.**
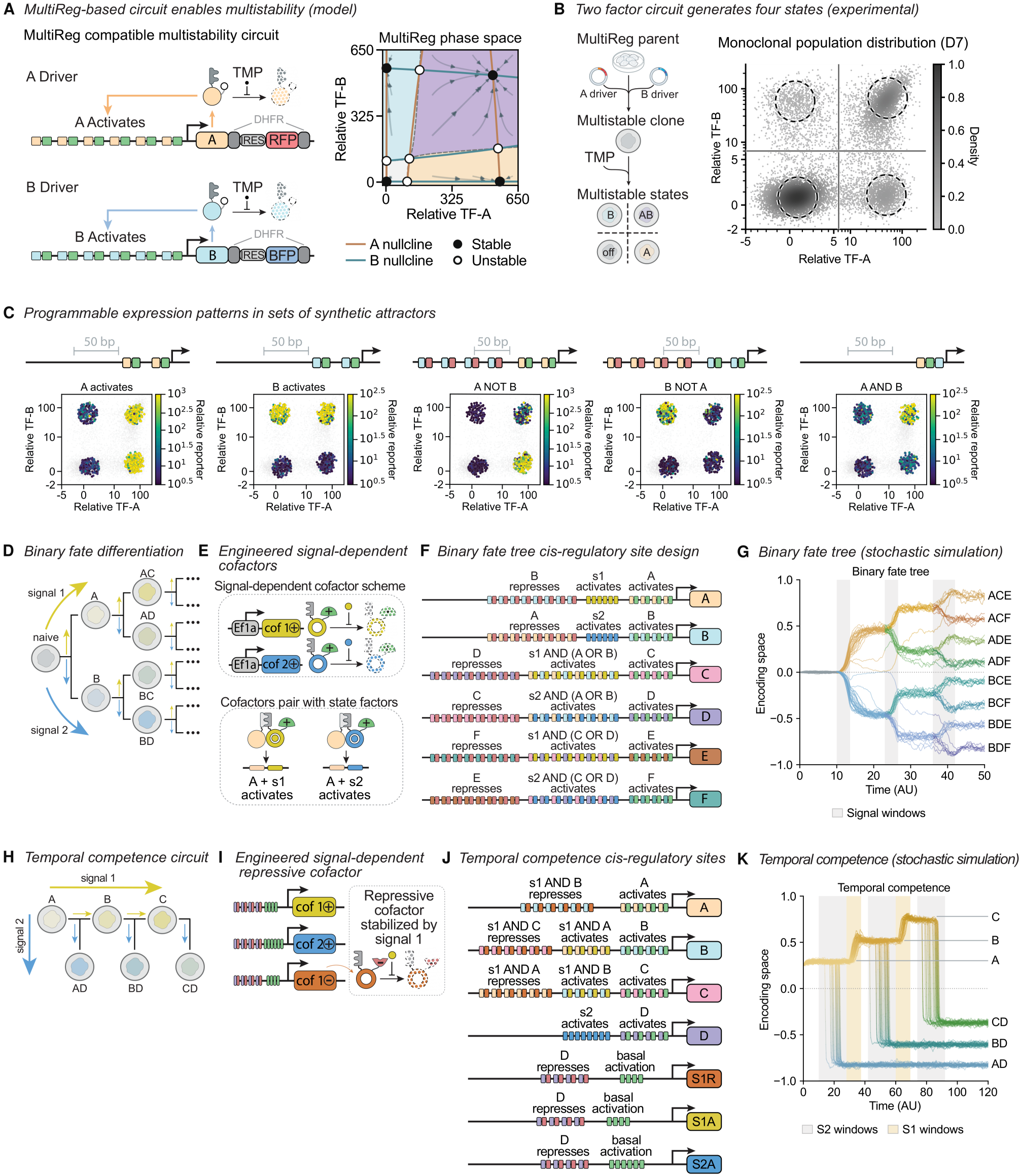
MultiReg supports synthetic cell fate control systems. **(A)** Construct designs for multistable circuits are predicted to generate four stable fixed points (filled) and five unstable fixed points (open). Curves mark the A and B nullclines. Gray curves trace simulated trajectories. **(B)** Monoclonal cells generate 4 attractor clusters after 7 days treatment with 100 nM trimethoprim (TMP). Grayscale indicates cell density. Dashed circles outline the four population attractors. **(C)** Expression of five MultiReg reporters, one per condition, in multistable cell clusters generated similar to **(B)**. Each dot is one cell sampled from a region defined by TFs A and B in that acquisition. **(D–G)** The MultiReg grammar enables the design of signal-steerable binary cell fate trees, in which two signals (yellow and blue arrows) progressively direct cells to ever more specific fates (schematic). **E)** Signal-dependent cofactor designs (schematic) resemble the earlier cofactors, except each one is unstable in the absence of its cognate inducer (circles) **F)** Design for a three level binary cell fate control circuit. Each of the six state TFs has a designed cis-regulatory region that dictates the differentiation circuit. **(G)** A simulated circuit with stochastic transcription noise shows the trajectories of individual cells exposed to one of the eight possible sequences of signals 1 and 2 provided in defined temporal intervals (vertical gray bars). Encoding space (y-axis) is a 1-dimensional projection of the TF concentrations (**Methods**). **(H–K)** The MultiReg grammar could also facilitate temporal competence programs (schematics). In this circuit design, signal 1 advances cells (upper row) from one progenitor state to the next, each controlled by a single TF (A, B, **C)**, while signal 2 induces terminal differentiation to fate that depends on the progenitor state (AD, BD, CD). **I)** To enable this circuit, signal-dependent activating (as in **(E)**) and repressing cofactors would be introduced. **J)** Four specific cis-regulatory regions controlling the TFs, along with three cofactor promoters collectively implement the differentiation circuit. **(K)** Stochastic simulations of the temporal competence circuit show that cells receiving signal 1 or signal 2 in different windows (gray and yellow bars) produce distinct fates.

We next asked whether the MultiReg grammar could in principle allow programming of signal-dependent cell fate control systems (**Fig. 5D**). To enable responses to external signals, we envisioned signal-responsive cofactors, similar to the type I cofactors described earlier, but incorporating degrons that cause their destruction in the absence of a stabilizing signal (**Fig. 5E**). Using these cofactors, the same input signal could be reused in different cell fate decisions, similar to the way Wnt, Notch, BMP, and other signals are used repeatedly in natural development (**Fig. S7B**).

We then asked whether the expanded grammar, including the signal-dependent cofactors, is sufficient to enable a binary tree, in which two signals progressively “steer” cells to a large number of possible fates (**Fig. 5D**). We designed a hierarchical, multi-layer circuit using MultiReg to encode cis-regulatory feedback that could program dynamic transitions rather than state stability alone. Each layer is a bistable switch between a pair of TFs, e.g. A and B, C and D, etc. (**Fig. 5F**). Within a pair, each TF activates its own expression and represses the opposite member of the pair through the activation-repression architecture established above (**Fig. 3G,H**). Two signals control each decision, activating either member of the pair through cis-regulatory binding sites. Once the first level decision is locked down, the presence of either A or B protein, together with the signal-dependent cofactors, permits the same two signals to control the next switch, between factors C and D. This switch in turn unlocks a third switch, between E and F, and so on. Stochastic simulations of this circuit design demonstrated how different temporal sequences of the two signals accessed all eight terminal TF states (**Fig. 5G**). Notably, this design scales exponentially in that every additional pair of TFs doubles the number of accessible states, with no additional cofactors or external signals required. It also relies exclusively on cis-regulatory interactions accessible within the MultiReg system. Together, these results show how the MultiReg cis-regulatory grammar is sufficient, in principle, to enable scalable and controllable fate control circuits.

Finally, we asked whether the same components could support a distinct differentiation architecture. Temporal competence circuits, such as those that produce the spatially layered architecture of the retina (Cepko 2014; Elliott et al. 2008; Mattar et al. 2015), involve the progression of cells through internal competence states which dictate what terminal state they will adopt upon differentiation (**Fig. 5H**). To design a temporal competence program, we introduced a repressive signal-dependent cofactor and allowed cis-regulation of cofactor expression (**Fig. 5I**). With these additions, it was possible to design a circuit in which cells progressively advance from one progenitor state to the next in the presence of signal 1, but can be diverted to a series of distinct terminal states in response to signal 2 (**Fig. 5H,K**). This design uses four input factors, and three signal dependent cofactors to generate a temporal competence circuit with three distinct terminal fates (**fig. 5J,K, S7C**). Repressive cofactors incorporate basal activation (**Fig. 4B,C**) and repression of signal-dependent cofactors (**Fig. 5J**) to enable irreversible terminal differentiation. Like the binary fate scheme, this design can be extended indefinitely with a single additional TF for each pair of progenitor and terminal states. In addition to these designs, other frameworks can also use MultiReg to enable modularly extensible dynamic programs with different design tradeoffs (**Fig. S8**). Together, these simulations demonstrate that MultiReg’s synthetic cis-regulatory grammar is in principle sufficient to support complex cell fate control programs.

## DISCUSSION

Cells use a set of incompletely understood grammatical rules to specify diverse gene expression patterns (King et al. 2020; Swanson et al. 2010; Solvason et al. 2026). MultiReg similarly allows specification of diverse expression patterns, but achieves its expressivity through a set of clearly defined, predictable grammatical rules. Binding sites for synthetic transcription factors and cofactors form MultiReg’s “words.” Pairing an input TF binding site with a cofactor binding site within their coupling distance produces a “phrase” that says how that TF will affect expression (**Fig. 1D,E**, **2B,C**). Additionally, dense sets of cofactor motifs can form a different type of phrase that specifies basal expression levels (**Fig. 4B**). When multiple phrases are sufficiently separated (∼26bp for most examples in this paper, **Fig. 2E,F**), they combine to form more complex “sentences” that express the full combinatorial response of the cis-regulatory region as a whole (**Fig. 3G,H,I**). Within these sentences, the amplitude of any given phrase can be quantitatively tuned (stronger or weaker) through the positioning (**Fig. 3A,B**), multiplicity (**Fig. 3C,D**), and spacing of sites (**Fig. 2E,F**), as well as mutations in binding site sequences (**Fig. 4E**), which collectively function, within this analogy, as “adjectives.” Finally, higher level cis-regulatory responses can be encoded by combining multiple distinct regulatory regions, whose outputs can sum to create even more complex response patterns (**Fig. 4F**). The overall grammar can be represented within a statistical mechanical model (**Fig. S5A** and **Fig. 3E**) that relates molecular parameters to expression patterns and is flexible enough to produce most possible binary responses to at least 4 inputs (**Fig. 4G**), and to enable exponentially scalable cell fate control programs (**Fig. 5**).

Within MultiReg, just a small handful of engineered components—TFs and cofactor variants—unleash an astonishing degree of regulatory flexibility. Why does this work? MultiReg’s key design principles are directly inspired by properties of natural eukaryotic gene regulation, including the prevalent use of multispecific binding, indirect regulation through cofactors, and interactions between transcription factors bound in the same region. In particular, MultiReg’s engineered cofactors, which bind multispecifically with its TFs, allow one to compose cis-regulatory phrases in which any TF can have either regulatory sign at any site. The two cofactor designs are complementary. Both allow flexible composition of phrases and sentences. However, type I cofactors permit more dense packing of regulatory information and greater regulatory amplitude, while type II cofactors are more tolerant of variation in binding site spacing, exhibit lower background activity, and allow use of DNA phasing to fine tune regulatory effects.

MultiReg’s functionality derives from natural properties of endogenous gene regulation. The distance dependencies of effectors, the phasing of binding complexes, and the rules by which multiple regulators combine to influence transcription all reflect aspects of the underlying eukaryotic gene regulation system and biophysical constraints. In particular, MultiReg’s cofactors exert their effects by recruiting endogenous cofactors, which can in turn recruit the broader repertoire of cofactors and transcriptional machinery required for transcription initiation. Thus, MultiReg connects simple, rationally programmable components to the expressive endogenous machinery of the cell, and provides a case study on how the design of cofactors and interactions dictate the deeper layers of natural regulation.

While powerful, MultiReg has limitations, some of which provide insights into the functional utility of natural regulatory mechanisms. For example, the decay of activation strength with distance from the promoter sets a relatively tight limit on how much regulatory information can be packed into the promoter proximal region. Natural gene regulation circumvents this limit by integrating dozens of inputs over thousands of bases in multiple enhancers through mechanisms such as DNA looping (Morgan et al. 2017). In the future, the ability to engineer distal MultiReg enhancers could similarly overcome the size limits identified here. MultiReg’s current implementation cannot access certain types of logic, such as synergistic non-linearly separable interactions over 3 or more inputs. MultiReg also does not explicitly incorporate modulation of epigenetic memory states. Natural gene regulation uses a more diverse repertoire of regulatory proteins and mechanisms such as phase condensates (Chong et al. 2018) to allow higher-order effector-effector interactions (Singh et al. 2021; Diamond et al. 1990; Mukund et al. 2023; DelRosso et al. 2023), generate more complex logic, and establish mitotically heritable epigenetic memory states. All of these capabilities could be incorporated in MultiReg through more complex cofactor designs and by expanding the synthetic cofactor library with additional effector domains known to provide specific synergies and different types of epigenetic memory (Bintu et al. 2016; O’Geen et al. 2019).

A programmable cis-regulatory grammar will be increasingly necessary as we begin to engineer synthetic multicellular tissues (Solé et al. 2024) and cell therapies (Allen et al. 2022; Roybal et al. 2016; Luo et al. 2026) that require differential regulation of many genes across cell states. In a synthetic tissue, each cell type will require its own profile of adhesion proteins, signaling molecules, and signal receptors (Toda et al. 2018), as well as enzymes and structural proteins (Workman et al. 2017) that define its cellular functions. These profiles must change as the cell undergoes dynamic transitions between states. Here, we have experimentally demonstrated a MultiReg circuit that establishes multiple attractor states, while allowing arbitrary regulation of downstream genes, and further showed computationally how the MultiReg grammar is sufficient to engineer dynamic fate control programs. We therefore anticipate MultiReg providing a foundational layer for the still-nascent “operating system” for synthetic multicellular biology.

## MATERIALS AND METHODS

### General experimental procedures

#### Plasmids and promoter design

We assembled most plasmids from synthetic double-stranded DNA by NEBuilder HiFi DNA Assembly or Golden Gate assembly. GenScript or Twist synthesized constructs with dense repeats that were difficult to clone. We used whole-plasmid sequencing to check construct identity. Table S1 lists the constructs used in the study. Annotated maps are present in CaltechDATA (Mun et al. 2026).

Most reporters use minimal TATA or YB-TATA promoters that drive transcription of mCitrine or another fluorescent marker (see supplementary table for specifics). Stable self-activating promoters used miniCMV as its core promoter to increase expression level. Binding sites upstream of these minimal promoters represent the main cis-regulatory region highlighted in the paper. These regions were initiated with generated random spacers of 100-1000 bases, with distances scaling to match the number of included binding sites. To deplete the spacers of motifs that may drive endogenous or off-target binding, we screened them against the consensus sequences of all profiles in the nonredundant JASPAR 2022 CORE collection across all taxa (Castro-Mondragon et al. 2022), both orientations of the synthetic TF sites, and potential cryptic TATA sequences. We excluded exact matches and matches with a single substitution. We also excluded the sequences ATATA and TATAT which could be recognized as TATA-boxes and/or minimal promoters. Most reporters carried the binding-site array upstream of a minimal YB-TATA promoter.

Protein expression constructs (non reporter plasmids) were primarily expressed by an EF1α promoter, although some early experiments used CAG and rare constructs used a TRE driven mini-CMV promoter. These constructs generally possessed an IRES sequence tagging the expression of a fluorescence reporter to measure fold expression.

#### Cell culture and transient transfection

We cultured HEK293T cells (ATCC CRL-3216) and their derivatives at 37 °C and 5% CO₂ in DMEM with 10% fetal bovine serum, 1 U/mL penicillin, 1 μg/mL streptomycin, 1 mM L-glutamine, 1 mM sodium pyruvate and 1× Gibco MEM non-essential amino acids. For passage and seeding, we washed cells with DPBS, detached them in 0.05% trypsin for 2 min, quenched with medium, centrifuged at 300 × g for 5 min and resuspended in fresh medium. We tested expanding cultures for mycoplasma on three occasions over two weeks before freezing low-passage stocks. Stocks were rotated after 30-40 passages. The CHO-HAC cells descended from MI-HAC cells provided by the Oshimura laboratory and were maintained under the same culture conditions with RPMI as the base medium.

For a standard 48-well HEK293T assay, we seeded 50,000 cells per well 18 h before transfection and typically delivered 50 ng reporter plasmid and 40 ng of each input plasmid using Lipofectamine 3000. We measured expression 30–48 h later. In diagnostic measurements extended to 72 h, we observed qualitatively similar responses. For CHO cells we used Lipofectamine LTX in Opti-MEM. The iPSC culture and transfection conditions are given under “Reciprocal reporters in HEK293T cells and iPSCs.”

In polytransfections (Gam et al. 2019), we prepared the plasmid groups as separate lipid complexes before adding them to the same well. This independent preparation makes the concentration of each plasmid a cell receives close to independent. As a result, TFs, cofactors, and reporter levels are independently varied over a wide range of construct copy numbers between individual cells. A fluorescent marker expressed from each regulator transcript reported its abundance. A separate reporter-delivery marker identified transfected cells even when the regulated promoter was inactive.

At the Allen Institute we used unedited parental WTC-11 iPSCs (WTC/AICS-0, Coriell GM25256, RRID:CVCL_Y803) from the Conklin laboratory at Gladstone and UCSF. We seeded 2.1 × 10⁵ cells per well in six-well plates and fed them fresh mTeSR medium with penicillin–streptomycin and a ROCK inhibitor. We used Lipofectamine Stem in Opti-MEM with 650 ng per construct, up to 2.6 µg per well. TF plasmids were complexed separately. For conditions with both scaffold and reporter, we mixed equal masses in Opti-MEM for 10 min before adding lipid. Complexes were incubated for at least 15 min at room temperature before addition to cells.

#### Stable cofactor lines

To establish piggyBac lines, we transfected HEK293T cells in 24-well plates with 400 ng cargo and 50 ng hyper PiggyBac transposase (Ding et al. 2005) plasmid per well. After 10 days of passage without drug selection, we stained for Halo and sorted cells with high fluorescence. We expanded the sorted population, isolated individual clones and selected for high fluorescent marker expression and the ability to activate and repress the corresponding test reporters (**Fig. 3F).**

HEK-616 expressed both cofactors from divergent EF1α promoters on pCDI-616. We used this clone for simultaneous four-reporter measurements (**Fig. 3I**). In HEK-636b, pCDI-631 supplied the tTA/Gal4-UAS driver and pCDI-636b carried the divergent, TRE-regulated cofactor cassette. The HEK-636b variant was used for the selected A NOT B and B NOT A tests (**Fig. 3G,H**), as well as the stable attractor assay (**Fig. 5B**). We maintained tetracycline-regulated lines on 4-epidoxycycline (CAS 6543-77-7) and withdrew it five days prior to transfection to allow cofactor expression.

#### Fluorescence acquisition and calibration

Transfected cells were prepared for flow cytometry measurement on a CytoFlex S using 100 µL of 0.25% trypsin for 5 min at 37 °C, followed by 300 µL of Hanks’ balanced salt solution containing 2.5 mg/mL bovine serum albumin and 2.5 mM EDTA.

Prior to analysis, cells were gated by forward and side scatter for cell shape and used forward-scatter area and height to select singlets. We compensated conventional fluorescence measurements manually in EasyFlow (Ma et al. 2024). For the eight-color assay, we used a CytoFLEX mosaic 88 spectral module and single-color controls for spectral unmixing. We estimated autofluorescence from wild-type cells in ten acquisitions.

Cells tagged with SNAP and Halo tags were stained when appropriate with their respective Janelia Fluor 646 ligands (**Supplementary Table 1**). We diluted 200 µM stocks in DMSO to a final staining volume of approximately 200 µL per well. We used 2 µM SNAP ligand for 20–30 min or 0.5 µM Halo ligand for 5–10 min. We removed the staining solution and detached the cells directly. Trypsin and flow buffer diluted the remaining dye.

To compare marker intensities across channels, we expressed each signal in mCitrine-equivalent units. We retained calibration cells with positive fluorescence in all four channels. For each channel, we divided the measured intensity I by the mean signal B of the background control. We then matched the 10th, 50th and 96th percentiles of ln(I/B) to the corresponding mCitrine percentiles by least squares. With mCitrine as the dependent variable, the fitted slope a and intercept b gave F_rel_ = e^b^(I/B)^a^. For mCitrine, a = 1 and b = 0.

#### Reporter controls, replicates and uncertainty

All measured reporters contained an associated co-transfected fluorescent protein to confirm transfection of reporter. In self-normalizing constructs, this is present on a separate EF1α promoter driving a SNAP tag on the same plasmid. In other cases, either a constitutive fluorescent protein or, when necessary, a cofactor component tagged with a fluorescent protein was used as the cotransfection marker for the reporter. Reporter activity was only scored in cells receiving sufficient amounts of this cotransfection marker, generally set to the 30th-90th percentile of all cells exceeding the threshold for fluorescent marker detection (Otsu, described below). Outputs marked as “relative reporter” were corrected for individual relative transfection by normalizing the cotransfection signal to the geometric mean of this binned population. For example, if the geometric mean of the bin expressed 10^5^ cotransfection marker signal, then a cell expressing 10^4^ of the cotransfection marker would be divided by this 1/10 adjustment to compensate for the expected lower reporter copy number.

For each expressed (non-reporter) protein component, we calculated relative fold expressions first by scaling the expression to the background fluorescent detection limit, defined by 10 independent measurements of background expression over several months. Next, cells are corrected for differences in color adjustment to represent similar relative concentration distributions (**Methods: Fluorescence acquisition and calibration**). We selected cells by marker fluorescence using the gates specified for each assay. Most use Otsu thresholding to divide cells into the LOW and HIGH measured fluorescence ranges unless otherwise specified. Cells in the LOW gate are expected to be untransfected by the construct measured by that fluorescent marker, but may still express low levels of the construct that are below the detection threshold.

Unless indicated, we performed each assay once. Cell counts refer to cells retained after gating. Intervals obtained by resampling cells within a well describe sampling uncertainty for that well. These intervals do not estimate variation between independent transfections.

#### Standard repressor assays with a cofactor-independent activator

To measure repression, we first activated mCitrine with dimerized Bcr zinc fingers carrying VP48 activation domains. This protein dimerizes through a Gcn4 domain unless otherwise specified and binds paired Bcr sites independently of the coiled coils that were being tested. Separate composite sites recruited the input TF and repressor cofactor. We could thus vary repressor recruitment while the activator remained present. We supplied Bcr separately for the design screen (**Figs. 2C, S1B,D and S2B**), the repressive effectors (**Fig. 2D**), the distance and position series (**Figs. 3B and S3C**) and the packed-site control (**Fig. S6A**). A constitutive EF1α promoter on the reporter plasmid drove Bcr expression for the response map in (**Fig. S3B**), the copy-number, dose and order comparisons (**Fig. 3D**, **S3G–I**) and the spaced-site controls (**Fig. S6A**). This self-activating single construct repressive reporter design was tested and confirmed to achieve a constant, saturating level of activation to compare repression against (**Fig. S3B**). A separate control in this experiment verifies that self-normalizing reporters expressing this EF1α downstream of the promoter do not have a meaningfully perturbed dose response curve.

The activity of the reporter with activators present but repressor proteins absent provided the unrepressed expression level. We calculated fold repression as the difference in expression when introducing the repressor to this reference condition. A value of 2 therefore denotes a halving of expression. Reference groups for the activated, unrepressed group had low levels of both repressor components (**Fig 2C, 2D, S1B,D, S2B, S3I, S6A**) or had high levels of both the input and cofactor but carried a cofactor with no repressor domain (**Fig 3B, S3C**). Background expression from an unactivated promoter provided the leak baseline that reporters were normalized to.

#### Smoothing dose–response curves and two-input maps

To estimate reporter activity at a given input level, we gave the greatest weight to cells with similar input levels. For curves, we measured the distance from the target along one input axis. For heatmaps, we used both axes. We measured distances in log₁₀ units.

*Dose–response curves*. For the reporter competition assay (**Fig. S9B**), we calculated the weighted median fluorescence at each TF level. We used a Gaussian width of 0.35 log₁₀ units. For the activating motif dose series (**Fig. S3E**), we instead grouped cells in overlapping windows 0.5 log₁₀ units wide, advanced in steps of 0.05. We retained windows containing at least 40 cells.

*Two-input maps*. For each pair of input levels, we estimated the local mean of log₁₀ reporter activity. For the iPSC, NOT, AND and XOR maps, we fit a plane to the single-cell measurements near each input pair and used its value at that pair (Gaussian-weighted local linear regression). For the activation and repression screens and the HEK293T maps in Fig. 3G,H, we averaged log₁₀ reporter activity across nearby input bins. We converted the estimates back to reporter units for display.

### Experiment-specific methods

#### Activation screen and cooperativity scoring (Figs. 2A,B, S1A,C and S2A,B)

We compared 32 designs on reporters carrying a single composite binding site. In the direct design the DNA-binding cofactor carried the effector. In the scaffolded design a third protein linked the input TF to the DNA-binding cofactor and supplied the effector. We varied the TF and cofactor by polytransfection, gated on reporter delivery and measured mCitrine at 48 h. To illustrate domain orientation in Fig. 2A and Fig. S2A, we used AlphaFold 3 predictions (Abramson et al. 2024) of the protein–DNA complexes and aligned the DNA for a common viewing direction in PyMOL 3.1.0.

We pooled cells across conditions and included only those positive for both the cotransfection markers confirming transfection of reporter and transfection of scaffolding cofactor (if applicable). We applied Otsu’s method separately to the log₁₀ fluorescence distributions of the TF and cofactor (DNA-binding cofactor) markers. This provided a LOW and HIGH population. A 3-fold buffer separated LOW and HIGH cells. Cells in this buffer were excluded to minimize confounds from mixed populations with sub-detection transfection levels. This gave each design a LOW-LOW, LOW-HIGH, HIGH-LOW, and HIGH-HIGH gate for each input-cofactor pair respectively. Let J be the both-HIGH fold change and S the stronger single-HIGH fold change. The activation score was log₂(J) and cooperativity was 1 − log₂ S / log₂ J (**Fig. S1A**).

Experiments which were not polytransfected relied on separate conditions that contained one input or the other, rather than using the two-dimensional binning. We ranked scorable designs by the product of strength and cooperativity. Two designs had nonpositive net both-LOW signals and undefined fold changes. Fig. S1A gives worked examples.

#### Repression screen and cooperativity scoring (Figs. 2C, S1B,D and S2B)

For the highlighted pCDI-176P repression reporter, four Bcr sites formed two proximal pairs. Their downstream edges lay 60, 69, 84 and 93 bp upstream of the annotated TATA box. The downstream edges of the four composite repressor motifs lay 138, 164, 190 and 216 bp upstream of the same reference. The screen varied in activation domain dimerization strategy (**Supplementary Table 1**) but in all cases dimerized Bcr ZF domains carrying a VP48 activator.

We compared 66 repressor designs, selecting cells which received both the reporter and the activating construct at sufficient levels. LOW and HIGH gates described above were used to quantify the responses. We divided the reporter signal with both repressor components LOW by the signal with both HIGH and took log₂ of the ratio as the repression score. We used the same both-LOW reference for single-component scores. Cooperativity was one minus the strongest available single-component score divided by the joint score. Fig. S1B shows the calculation. Missing quadrants in the screen remain unscored for that state.

#### Effector exchange assay (Fig. 2D)

In the effector-exchange assay, the optimized type I cofactors were used for their greater functionality with repressors. Each cofactor domain was identical, aside from the modular exchange of the effector domain across conditions. We measured the activation of four composite binding sites against four distal activating sites (for repressors). We again grouped cells into LOW and HIGH bins for the input TF and cofactor. Each combination has a displayed geometric mean reporter expression level. Repressors set the activity with activator only to 1-fold so that repressor shows up as fractional fold change.

#### Complex-dependent specificity (Fig. S2C,D and S6B)

##### Matched complex

For a single composite site and the scaffolded NFZ cofactor, we calculated the geometric mean of delivery-corrected fluorescence with both components HIGH and with both LOW. Leak expression was defined as the activity in the absence of inputs. Background was the activity in cells which were transfected with inputs but no reporter plasmid. (active - background) / (leak - background) gave 118-fold activation

##### Component exchange

We kept the reporter fixed and exchanged the input TF, cofactor or scaffold for similar, non-cognate domains (**Fig. S2C,D**). We compared measurements with predictions for the same cell populations.

##### TF–site recognition

We varied the TF and reporter binding site (**Fig. S6B**). For each tested combination, we divided delivery-corrected expression by that reporter’s no-effector control in the same experiment.

#### Motif intersite spacing (Fig. 2E,F, S2E)

We held the activating cofactor site fixed and varied the gap to the input TF site from 2 to 100 bp at 15 spacings. We compared the complete complex with the cofactor alone, using the both-LOW reference for each spacing as in the matched-complex assay. We averaged the two standard-linker experiments with equal weight (**Fig. 2E**). We tested the short and long linkers once each (**Fig. S2E)**.

A hill trend was fitted to the values for both the direct and scaffolded design where expression with intersite distance d is given by E(d) = *a + (b-a)/(1 + (d/K)^n^)*. Here *a* is the minimum/leak expression value, *b* is the fitte*d* hill maximum, d is the distance between binding sites, *K* is the decay midpoi*n*t, and n is the hill exponent. Fitted values for the scaffolded design were a = 1.921, b = 21.279, K = 17.993 bp and n = 5.763.

We divided scaffolded activity at each spacing by E(d). For the nine spacings from 2 to 32 bp, we fit these ratios to 1 + A cos[2π(d − δ)/P] where A is the fractional amplitude, P is the period and δ is the position of the first peak. We estimated all three parameters simultaneously by unweighted least squares, yielding A=0.427, P=10.72 +/− 0.76 bp (SE) and δ=10.44 bp (Fig. 2F). We calculated pointwise 95% confidence intervals for the fitted curve using the profile F method, holding the Hill fit fixed.

#### Motif order, distance, and copy number repressor screen (Fig. S3I, 3D, S3G,H)

We used the self-activating format of the standard repressor assay. In 18 reporters, we varied the number of Bcr site pairs and repressor motifs and which set lay closer to the core promoter. At 30 h, we corrected mCitrine for delivery using the mean SNAP signal in each gated condition.

For each reporter, we used the geometric mean expression with both repressor components LOW as the activated reference. For fold activation (upper-left triangle), we divided this value by basal expression for the same site order. For fold repression (lower-right triangle), we divided it by the geometric mean with both components HIGH on the same reporter.

The copy number and response curve series focused on just the two Bcr sites and one to four repressor motifs (**Fig. 3D, S3G,H**). The dose response series gated for high expression of BFP and binned cells by mCherry. The dashed line shows the mean for the one-motif reporter with low TF (0.01 < mCherry < 10) and high KRAB cofactor. The open marker zero-repressor site points are estimates of the observed contribution from KRAB overexpression even in the absence of binding sites.

#### Distance of activating motifs from the core promoter (Fig. 3A, S3A)

We placed motifs recruiting NFZ, VP48 or VPR at 10, 304, 505 or 809 bp from the core promoter. After selecting cells for transfection, we used a calibrated high-expression gate for both the input TF and the cofactor. At each position, we expressed reporter output relative to basal activity (**Fig. 3A**)

We fit the four measurements for each activator separately (**Fig. S3A**) and compared these fits with a joint fit in which all three activators shared a decay length.

#### Position of repressor motifs (Fig. 3B, S3C)

We supplied BcrZF–GCN4–VP48 on pCDI-016H as in the standard repressor assay. We held the Bcr sites fixed and moved the motifs recruiting KRAB, KRAB (I62A) or SID (**Fig. 3B**). In a second series, we compared KRAB with the binding complex alone at four positions relative to the Bcr sites (**Fig. S3C**). For each complex, we divided the mean of the three distal responses (304, 505 and 809 bp) by the proximal response (10 bp). To measure unrepressed expression, we used a cofactor lacking the repressor domain (pCDI-284-NE8). The dashed line shows this control with the TF and cofactor both HIGH, expressed relative to the same basal level.

#### Activating motif copy number (Fig. 3C and S3E)

We compared reporters with one, two, three, four or six proximal NFZ motifs. We retained cells between the 40th and 90th percentiles of BFP fluorescence, which tracked delivery of the scaffold and reporter.

##### Copy number (**Fig. 3C**)

We pooled cells across the 6 × 6 input grid for each reporter and expressed activation relative to its basal output.

##### TF dose (**Fig. S3E**)

We selected cells expressing high mCherry concentration and grouped them by iRFP. In each window we divided the geometric mean of the cellular mCitrine/BFP ratios by the geometric mean of the same ratios in that reporter’s OFF group.

#### Repression by KRAB through dense cofactor sites (Fig. S6A)

We used the repressor copy-number reporters to test whether the KRAB cofactor repressed expression when the recruiting TF was LOW. Two and four spaced motifs from the copy number series were used as a reference control.

For eight adjacent cofactor sites, we supplied Bcr separately on pCDI-016EH and omitted the recruiting TF. Fold repression was calculated using the standard method and normalized to a condition recruiting a complex with no KRAB domain. We calculated 95% intervals for each ratio from the difference in mean log signals using Welch’s t method.

#### Integrated reporter cell line generation (Fig. S4A–C)

We used TALENs to integrate a landing pad at AAVS1. The landing pad conferred puromycin resistance and constitutively expressed DHFR-tagged mCitrine. We used Bxb1 to replace the EF1α promoter with the designed minimal promoter. Loss of constitutive mCitrine expression marked successful exchange. We added 5 mM trimethoprim (TMP) at transfection to stabilize the reporter.

For the direct cofactor, we compared the integrated reporter with the same promoter on a plasmid. For scaffolded cofactors, we compared proximal, distal and paired motifs in AAVS1, piggyBac and plasmid reporters. We used a separate fluorescence scale for each format.

#### Quantification of competition between reporters (Fig. S9B)

We compared the expression of a singly integrated reporter in CHO-HAC-192 cells in the presence or absence of a competing population of transiently transfected reporter plasmids. Competing reporters carried an identical cis-regulatory region but expressed HaloTag instead of mCitrine to allow independent confirmation that reporters were present and expressing.

We tested both a monomer and a cooperative complex as the activator to compare multiple dose response curves of differing sensitivities. We compared mCitrine expression at matched TF levels using the dose–response curves described above. For Halo, we used a no-activator control containing both reporters. Shading shows pointwise 95% confidence intervals from 2,000 bootstrap samples of cells within wells.

#### Reciprocal reporters in HEK293T cells and iPSCs (Fig. 3G,H, S4E)

Each reporter contained two proximal activating motifs and four distal repressing motifs. In the A NOT B reporter, A recruited the activator and B recruited the repressor. Exchanging the input binding sites produced the B NOT A reporter.

##### HEK293T cells

We transfected HEK-636b cells with 50 ng of either pCDI-765 (A NOT B) or pCDI-766 (B NOT A) and 40 ng each of pCDI-632 (A, ZF21) and pCDI-633B (B, ZF93) (**Fig. 3G,H**). The cells stably expressed the cofactors from pCDI-636b under the control of the pCDI-631 driver. We compared the measured mCitrine response with the model prediction for each reporter. This condition was displayed in the main text because it matched the A and B TF identities chosen in the rest of the paper. An equivalently successful experiment had measured the same two reporter plasmids used in WTC-11 iPSCs, pCDI-710 (A NOT B) and pCDI-711 (B NOT A), in HEK293T cells stably expressing both TFs and cofactors (**Fig. S4E**).

##### iPSCs

We transfected WTC-11 cells with either pCDI-710 (A NOT B) or pCDI-711 (B NOT A) (**fig. 3G,H**, right). The input plasmids were pCDI-635B (A, BcrZF) and pCDI-259 (B, ZF37). For each reporter, four wells received the cofactor plasmid pCDI-616 and either A alone, B alone, both inputs or neither input. A fifth well received the activating input alone without pCDI-616. We used the wells containing both inputs and pCDI-616 for the response maps. We corrected mCitrine fluorescence for delivery using the Halo marker on pCDI-616.

#### Scaffold mediated recruitment calibration (Fig. S9A)

We compared monomeric, dimeric and scaffold-mediated activation on a reporter with six pairs of Bcr sites. Each condition measured relative reporter expression for different methods of recruiting monomeric and composite binding complexes to the six paired binding sites. Outputs were binned by the amount of input TF received to generate dose response curves, normalized in plotting to the inferred kd of the Bcr monomer dose response curve. The control expressed the coil-dependent zinc-finger with no activating partner.

#### Three-input reporter responses (Fig. S5C)

We measured all reporters against the possible expression combinations of A, B, and C. Because of color-demixing limitations, for each experiment two of the TFs were independently varied, and the third was categorically included or excluded in the reporter cotransfection mix. This provided effective 2d slices of the low input and high input conditions for the third input dimension. Results show six reporters designed heuristically in a single round, rather than a selection of the best performing designs.

#### Simultaneous four-reporter measurements (Fig. 3I)

Four reporter, four input experiments were enabled by the use of the mosaic attachment to the CytoflexS. The four TFs were marked with new, spectrally distinct markers: emiRFP703, mCerulean, miRFP720, and LSS-mKate2 for A-D respectively. The four reporters were assigned to the better characterized fluorescent markers mCitrine, mCherry, mTagBFP2, and iRFP670, which had the least significant spectral overlap during initial calibrations.

We designed the promoters heuristically in a single round, testing fewer than three designs per target function. We introduced four reporters into HEK-616 cells and measured all four TF markers and all four reporter signals in each cell. A well containing the reporters alone supplied the no-input control.

Spectral spillover between transfected components resulted in some imperfect demixing. This led to abnormal bimodal expression populations, with high expression of other fluorescent proteins bleeding into the spectrum as low–but above threshold–expression of the measured fluorescent marker. To separate these groups, we fit a two-component Gaussian mixture to log₁₀ fluorescence values from cells with positive signal. We used the midpoint of the two means as the lower cutoff, taking the higher group. We repeated the fit above this cutoff to obtain the upper cutoff and avoid outlier expressing cells as usual (seed 42). We selected cells between the cutoffs for every transfected TF and with all four reporter signals ≥ 0.01, indicating enough leak signal that the reporter had been transfected. Across 15 nonempty input combinations, 23,978 cells passed these gates.

To generate the single cell UMAPs, the four input TF markers were used to define cell cluster position. We represented a transfected TF by its log₁₀ fluorescence and an omitted TF by −3 with Gaussian jitter (SD 0.05). We standardized each feature and sampled 500 cells per combination for UMAP (7,500 cells). We displayed the same 100 cells per combination on each map (1,500 cells). For color, we divided each cell’s reporter signal by that reporter’s median in control cells above the 60th percentile in all four reporter channels.

#### Binding site mutant affinity measurement and nonmonotonic function (Fig. 4E, S6C)

Binding site variants were informed heuristically by the effects quantified in Bashor et al., 2019 (Bashor et al. 2019). The plot legend labels m1, m2, and m3 do not refer to the number of mutations, but rather enumerate different single site mutational variants. Specifically, we prioritized single site mutations that modified A/T for less severe effects, G/C for greater effects, with central binding sites targeted as a second strategy to increase mutation potency. The main figure normalizes each curve to its own minimum and maximum to isolate the response shift (**Fig. 4E**, left).

The full calibrating screen used two ZF-p5 inputs which could homodimerize through a p6-p6-NFZ cofactor scaffold. Activity dose response curve displays activation as a function of input concentration in cells gated for expression of the scaffolding cofactor (**Fig. S6C**). Higher affinities squelching at lower concentrations reflects that the loss of activation in this squelching affect is driven by the displacement of complex by the monomeric binders, which occurs at lower concentrations with higher affinity DBDs.

The nonmonotonic function in Figure 4E was designed using the two proximal activator and four distal repressor strategy used in other parts of the paper, except both inputs were the same TF. Mutations were applied to the repressive cofactor’s binding sites to drive loss of activation at higher concentrations (**Fig. 4E**, right). The displayed dose response curve was gated for inclusion of both the activating and repressing cofactors.

#### Basal expression of dense sites and resulting response functions (Fig. 4B,C)

For each reporter, we divided the geometric mean of the cellular fluorescence ratios at low TF levels by the same statistic in a fluorescence control from the same experiment.

##### Dense sites

We tested two, four, six or eight activating-cofactor sites spaced 17 bp center to center. We measured mCitrine/SNAP in cells between the 80th and 96th percentiles of SNAP with both TF markers between 0.01 and 10. (**fig. 4B**)

##### Spaced sites

Spaced data was pulled from the no-input condition in the *Activating motif copy number* experiment. Values displayed with 0 activator sites are predictions. Model fits are displayed in the green and blue lines for the core model against the experimental binding sites and their measured cofactor expression levels.

NOT A and NOT B response functions used dense activator sites to drive basal activity and recruited A or B respectively as a repressor upstream of the basal activating group. Activity is reported as described in standard 2d heatmap processing (**Fig. 4C**).

#### Monoclonal multistability assay and downstream logic (Fig. 4D, 5B,C, S7A)

Monoclonal pCDI-636b cells were transfected with pCDI-516b and pCDI-518b, each with six composite self-activating sites upstream of a minimal CMV promoter. These constructs expressed the A (ZF 21) and B (ZF93) zinc-fingers and distinct IRES associated fluorescent proteins to measure expression. Both the TF and the fluorescent marker were tagged with the DHFR degron. Degrons were stabilized with 100 nM TMP (Trimethoprim) and measured 7 days after induction (**Fig. 5B**). Cells were transformed into logicle space before Otsu thresholding to better emphasize the shape of clusters.

After allowing the cells from the above clone to return to their basal expression state, they were reinduced with 150 nM TMP, and cultured for 10 days (**Fig. S7A**). The full distribution of resulting stable clusters were transfected with 7 distinct reporter constructs. NOT-A and NOT-B functions were excluded from the figure for simplicity. Expression was measured 48h after transfection. Cells receiving between 70th and 90th percentile cotransfection marker were analyzed in clusters defined by the full population distribution representing the attractors (**Fig. 5C**). Expression from an earlier induction time point without clustering was used for the A AND B demonstration in an earlier figure (**Fig. 4D**).

### Modeling and computational analysis

#### Equilibrium binding and promoter output (Figs. 2B,C and S5A,B)

We first solved mass action for the free TFs, cofactors and assembled complexes. We then enumerated their possible placements on the promoter. A complex bound at one site contributes its free concentration divided by the DNA dissociation constant. In a two-site bridge, the second arm binds at an effective local concentration. For each binding configuration, we calculated weights for a silent promoter, basal machinery recruitment and activator-dependent recruitment. The mean transcription rate is the sum of the corresponding rates weighted by their probabilities. **Supplementary Text**, pg. 10, “Equilibrium model of promoter activity” gives the binding rules and rate equations (Eqs. 1–7).

#### Parameter fitting and reporter comparisons (Figs. 3A,C–E,G,H, S5C,D)

We fit 44 parameters jointly to 33 conditions in six assay families. We gave equal weight to errors on logarithmic and linear scales and included separate affinity constraints (**Supplementary Text**, Eq. 9 and **Table 1**). NFZ, VP48 and VPR shared a fitted decay length of 64.2 bp, with a separate residual effect for each activator. Results of independent fit compared to this joint fit are shown in figure S3A.

We extended this core model to allow interactions between neighboring bound factors and a ceiling on activation. We added measurements from dense arrays, repression series with four or eight Bcr sites and three simultaneous reporter outputs (mCherry, iRFP and mCitrine) to the training set. We retained the parameters from the original fit for maximum rate for each effector and its distance dependence to minimize overfitting. The Supplementary Text lists the other shared and refitted parameters.

For each response with positive measured and predicted values, we calculated fold error by dividing the larger value by the smaller. The dotted lines mark twofold agreement. The shaded region includes responses with a fold error of at most two or an absolute difference of at most three reporter units to cover values that are both effectively inactive, but predict below detectable expression.

#### Enumeration of accessible functions (Fig. 4A,G)

To calculate the accessible combinatorial responses for different categorical capabilities, we used signed linear-threshold promoters as the basic unit for enumerating functions. The basic library is able to activate to an analog expression level in response to a single input. However, without MultiReg’s contextual regulation, we assume that this expression level must have the same sign across different promoters. We report the largest set of response functions that can coexist. For example, in the 2 input function, we can describe the possible functions in a 3 digit binary code, exhibiting whether the first input, second input, and reporter are active respectively. [111], and [101] are examples of compatible functions. [011] and [111] are similarly compatible. [011] and [101] cannot coexist, even though both are part of other accessible sets. This leaves the maximum at 2 in the absence of any additional capabilities and without counting the “always off” and “always on” patterns.

Extensions to these rules come in four different forms. Contextual regulation means that the same input can have any sign for any response function in its multiplicative contribution to expression level. Basal activation means that [001] and any related functions of higher input are valid accessible functions. Conjunctive logic means that we allow sub thresholding activation levels to combine to be active. Consider an analog example of this producing the A AND B function after thresholding is applied. [0,1,0.2], [1,0,0.2], and [1, 1, 1] collectively represent the A AND B function, as they meet the threshold of the on state being 5x the highest off state.

Summing of independent promoters allows that any response function which is the sum of two simpler functions can be accessed by combining their results. For example, being active in the A only and B only states in a two-input grid produce the XOR function. We measure up to four combinations and four inputs primarily for practicality and computational reasons, as the number of 5 input functions was computationally prohibitive to enumerate using this strategy.

For the experimental library, we used a similar strategy to enumerate the practically accessible functions. These calculations were done using an earlier fit with parameters included in Table 1 of the Supplementary text. This fit was more constrained and should not artificially inflate expressivity. A function was considered accessible if, for all possible binary combinations of inputs, its weakest intended ON state was at least fivefold above its strongest intended OFF state. In the displayed scenario we allowed up to two-way AND, assumed TFs were fully orthogonal, and allowed up to four parts by Boolean OR. We counted each distinct truth table once and reported the smallest number of parts that reached it.

#### Feedback dynamics and pulse simulations (Figs. 5A,D–K, S7B,C and S8)

We used the equilibrium model to calculate TF production as protein concentrations changed. For each circuit, we specified the initial concentrations, cofactor levels, production and loss rates and signal schedule (**Supplementary Text**, Eq. 10).

##### Fixed signals

We calculated steady states in the absence of signal. We classified a state as locally stable if all eigenvalues of the full Jacobian had negative real parts.

##### Pulsed signals

We used the augmented model to simulate eight orders of three pulses in the binary tree (Fig. 5G) and varied the arrival time of signal 2 in the temporal competence circuit to simulate random differentiation noise (Fig. 5K). We modeled stochastic production and loss with 250,000 effective molecules per reference DNA dissociation constant. We assigned fates from unsmoothed concentrations. Time is in model units.

The secondary model simulations in **Fig. 5A** and **S8C-F** used an older variation of the parameter fit that had a bound on minimum decay distance (90 bp) which was replaced in later figures due to modestly worse data fitting.

To visualize the simulated cell fate trajectories, we projected the concentrations of all state-defining TFs onto a single axis, termed encoding space. For the binary fate tree, we weighted earlier fate decisions more heavily than subsequent ones (Fig. 5G). For the temporal competence circuit, successive progenitor states occupied progressively higher values, while activation of D shifted cells into distinct terminal states at lower values (Fig. 5K).

AI coding tools assisted with adapting the equilibrium calculations to signal-dependent factors, implementing parameter fitting and plotting the correlations.

## Acknowledgements

M.B.E. acknowledges support from the Howard Hughes Medical Institute.

## Author contributions

E.M. and M.B.E. conceived the study. E.M. led the experimental work in HEK cells, developed the model and analysed the data. E.L. performed the activator and repressor position assays and the effector-domain comparisons. G.T. performed the induced pluripotent stem cell experiments and analysed the resulting data. R.Z. advised on the overall direction of the study and provided feedback on the project. E.M. prepared the figures with input from M.B.E. E.M. wrote the original manuscript. M.B.E. contributed to the writing. E.M. and M.B.E. revised the manuscript. M.B.E. supervised the project.

## Funding

This work was supported by the Alfred P. Sloan Foundation through Matter-to-Life grant G-2024-22436 to the California Institute of Technology (M.B.E., principal investigator). The Paul G. Allen Frontiers Group also supported this work through the Allen Discovery Center for Cell Lineage Tracing (award UWSC13408). E.M. received partial support from the 4D Nucleome (4DN) Program of the National Institutes of Health (award U01DK127420). E.M. was supported from 2020 to 2023 by a U.S. National Science Foundation Graduate Research Fellowship. This material is based upon work supported by the National Science Foundation Graduate Research Fellowship Program under Grant No. 2139433. Any opinions, findings, and conclusions or recommendations expressed in this material are those of the authors and do not necessarily reflect the views of the National Science Foundation.

## Competing interests

E.M., E.L., G.T. and R.Z. declare no competing interests. M.B.E. serves as a scientific adviser or consultant to TeraCyte, Plasmidsaurus, Asymptote Genetic Medicines Spatial Genomics, and Principle Bio.

## Data and code availability

All data and analysis code are uploaded to CaltechData (Mun et al. 2026).

## AI use declaration

The authors used ChatGPT and Codex (OpenAI), Claude and Claude Code (Anthropic), Perplexity AI, and Gemini and Antigravity (Google) for manuscript formatting, proofreading, machine reproducibility, assembly, and for assistance with some coding and data analysis, with the resulting code to reproduce the outputs being available at CaltechData. The authors take responsibility for the final manuscript.

## Supplementary information

The supplementary PDF includes Supplementary Text, Table 1 (model parameters), and Figs. S1–S9. Data S1 (figure data) and Table S1 (constructs) are supplied as separate files.

## Notes

https://data.caltech.edu/records/zgn73-2dk10

