## Supplementary Text for "A synthetic cis-regulatory grammar"

##### Equilibrium model of promoter activity

###### A states and weights model predicts transcription

**Fig. S5A** pairs each schematic promoter with its resulting statistical weight, which will be a helpful guide for following the enumeration of interaction logic.

MultiReg uses a statistical mechanical model (Gertz et al. 2009; Fiore and Cohen 2016; Garcia and Phillips 2011) to predict expression from the concentrations of transcription factors and cofactors along with the arrangement of binding sites in the cis-regulatory region. To understand how this model is built, consider a promoter with just one regulatory binding site. The site can be vacant or occupied by a protein. In either case, the promoter can transiently recruit endogenous transcriptional machinery and produce basal expression (leak). A bound activation domain can also recruit machinery into a productive state characteristic of that effector and distinct from leaky expression. We enumerate all possible promoter states that produce these three transcriptional states (silent, basal endogenous, and activated). Transcription factors binding to regulatory sites change the probability of each state. For example, an activation domain bound near the promoter can make a favorable contact with the transcriptional machinery. This favorable contact lowers the free energy of the system when both are bound. As the free energy of a state decreases, the promoter becomes more likely to be found in that state at equilibrium.

This probability is quantified using the Boltzmann equation. We use the silent promoter with no regulatory protein or machinery bound as our reference state with $\text{weight} = 1$. If a state differs from this reference by a free energy, $\Delta G$, its statistical weight is $\exp\left(-\frac{\Delta G}{k_{\mathrm{B}} T}\right)$, where $k_{\mathrm{B}}$ is Boltzmann’s constant and $T$ is the absolute temperature. A state with twice the weight of another is twice as probable at equilibrium. To find the probability of any one state, we divide its weight by the total weight of all the states the promoter can occupy.

Each state also has a transcription rate. This tells us, at equilibrium, how much RNA the promoter produces per unit time while it occupies that state. To obtain the mean rate, we multiply each state’s rate by its normalized statistical weight, and sum those weighted rates across all states.

For a promoter with any number of sites, let $\sigma$ specify which sites are occupied, which molecules occupy them, and whether those molecules are part of a tethered complex. Let $s$ denote the transcriptional state of the promoter. If $Z_{\sigma,s}$ is the weight of the combined state, the probability and mean transcription rate are

$$P_{\sigma,s} = \frac{Z_{\sigma,s}}{\text{total weight of all states}}, \text{transcription rate} = \sum_{\sigma,s} P_{\sigma,s} \beta_{s,\oplus}. \tag{1}$$

The silent state has rate zero. The basal and activator-recruited states transcribe at rates $\beta_0$ and $\beta_{\oplus}$, respectively. Each effector has one recruited-state rate across assays.

Even in the absence of synthetic factors, endogenous machinery can bind the promoter and initiate transcription. The relative machinery weight $M_0$ tells us how often the empty promoter occupies this basal state compared with the silent state. The probability of basal recruitment is $\frac{M_0}{1+M_0}$. We express transcription rates relative to the mean rate of the empty promoter, $\frac{\beta_0 M_0}{1+M_0}=1$.

When a synthetic activator is bound, the promoter can also recruit machinery through its activation domain. It was necessary to make this state distinct from the endogenous leak state, as otherwise no fitted parameters could describe all activators while producing a constant level of leak. As a result, we assign $M_{\oplus}$ for the reference machinery weight of this additional state. Its value depends on which effector the experiment uses (Table 1). The number and positions of bound activation domains then determine how strongly they favor this state. A bound repressor can reduce the probability of transcription from any state and drive the mean output below 1.

##### DNA occupancy depends on free protein and the geometry of each contact

A soluble species at free concentration $[x]$ binds one cognate site with weight $\frac{[x]}{K_x}$. A complex that bridges two sites has only one concentration in solution but two distinct binding contacts. We account for this by giving the tethered second arm an effective local concentration $J$ (Wiggins et al. 2009; Van Valen et al. 2009). This concentration is higher than most observable TF concentrations, producing a source of the effective cooperativity observed experimentally when binding in complex. The statistical weights ($w$) for each of the $m$ binding events in a regulatory region are then described in their general form by equation 2.

$$w_{\text{one}}=\frac{[x]}{K_1}, w_{\text{bridge}}=\frac{[x]J}{K_1 K_2}, W_{\sigma}=\prod_{m\in\sigma} w_m \tag{2}$$

This mechanism is supported by experimental data (**Fig. S2E**) demonstrating that extending the linkers of cofactors decreases their cooperative effectiveness. This result is consistent with the fact that a longer linker would allow a wider search around its bound partner, resulting in a lower effective concentration.

Each elementary DNA site accepts one occupant. Single-arm placements require a cognate site. A two-arm complex can bridge two unoccupied sites whose centers are 11 bp apart if at least one arm makes a cognate contact. For each contact, $K$ is the cognate dissociation constant for a match and $K\delta$ for a mismatch, where $\delta$ is the fitted affinity penalty. An unoccupied site contributes unit weight.

##### Mass action gives the free concentrations available to bind DNA

Before evaluating promoter occupancy, we solve for the concentrations of all free and assembled proteins. Consider a protein monomer with total concentration $[x]_{\text{tot}}$, a binding partner pool of total concentration $P$, and a dissociation constant $K_p$. The total ligand concentration is the sum of its free and partner-bound concentrations.

$$[x]_{\text{tot}}=[x]+P\frac{[x]}{K_p+[x]} \tag{3}$$

Inputs compete for a common coiled-coil partner on activating and repressing cofactors. In a three-component, type II scaffold complex, a second effector-specific coiled-coil binds the DNA-binding cofactor independently. The fraction of scaffolds carrying both partners is the product of the two handle occupancies. Free monomers, partially occupied scaffolds, and complete complexes each enter the DNA occupancy calculation at their own concentrations.

##### Reporter DNA load and integration

We do not account for DNA binding as a contributor to mass balance equilibrium. This assumption is informed by an experiment assessing how reporter load affected output. We compared integrated reporter expression with and without an identical reporter added at high concentration ectopically and expressing a different fluorescent marker (**Fig. S9B**). For both activators, the observed differences between cells that did and did not receive ectopic competitor plasmid were consistent with cell-sampling variability at the 99% confidence level. This indicated that even high concentrations of additional competing DNA had minimal effect on effective protein concentrations. Transient Halo expression confirmed activity of the competing reporter.

#### Bound activators contribute distance-dependent recruitment energies

Each bound activation domain can make its own favorable contact with the recruited machinery of the endogenous activating microenvironment. When the contacts contribute independently, their free-energy contributions add, so their statistical weights multiply. We therefore give the recruited state one gain for each contact, then use Equation 1 to calculate how often the promoter occupies that state.

For activator $\oplus$, $\omega_{\oplus}$ is the zero-distance gain and $\Lambda_{\oplus}$ is the minimal activation that is approached at very long distance. NFZ, VP48 and VPR have separate residual fractions but share the fitted decay length $\lambda = 64.2\,\text{bp}$ in the primary model.

$$\omega_{\oplus}(d) = 1 + (\omega_{\oplus} - 1)\left[\Lambda_{\oplus} + (1 - \Lambda_{\oplus})\, e^{-d/\lambda}\right] \tag{4}$$

In Eq. 5, $i$ indexes each bound activation domain and $d_i$ is its distance from the core promoter. The resulting gain $A_{\sigma}$ is zero when no activator is bound. For a configuration carrying at least one activator, the product in Equation 5 calculates the total activation contributed by all bound activation domains.

$$A_{\sigma} = \prod_{i} \omega_{\oplus}(d_i) \tag{5}$$

Two partially bound complexes can each occupy one of the recognition sequences within a composite motif. Each bound activation domain contributes one factor to the product. Such a state carrying two activation domains (e.g. $\text{A}\oplus$ complex bound to the A site and $\text{B}\oplus$ bound to the $\oplus$ site of a single $\text{A}\oplus$ composite site) contributes twice to the product.

Repression varied little with distance over the range tested. We therefore assign each bound KRAB domain a distance-independent factor $\omega_{\ominus|\oplus}$. The first subscript identifies the repressor and the second identifies the activator environment. This factor is the energy penalty provided by the co-recruitment of the KRAB domain with the activating machinery. In an environment where only one synthetic activator can be recruited, as is the case for most data in the set, we simply write $\omega_{\ominus}$. For $n_R$ bound KRAB domains, the combined factor is

$$R_{\sigma} = \omega_{\ominus}^{n_R} \tag{6}$$

For a configuration with DNA-binding weight $W_{\sigma}$, the silent, basal and recruited weights are

$$Z_{\sigma,\text{silent}} = W_{\sigma}, Z_{\sigma,\text{basal}} = W_{\sigma} M_0 R_{\sigma}, Z_{\sigma,\oplus} = W_{\sigma} M_{\oplus} R_{\sigma} A_{\sigma} \tag{7}$$

For two activators and one repressor, the recruited weight is $W_{\sigma} M_{\oplus} \omega_{\oplus}(d_1)\, \omega_{\oplus}(d_2)\, \omega_{\ominus}$. Moving one activator changes its own factor. One bound repressor reduces both machinery-bearing weights by the same proportion. In Eq. 1, the shared machinery state couples the effects of these domains through the normalization over all configurations.

#### Between-experiment normalization for parameter fitting

Single-color controls expressed from the same core promoter place the input markers on a common fluorescence scale. This optical correction assumes comparable delivery distributions in the calibration wells. For corrected fluorescence $x_j$, the construct and marker group determine the conversion to total protein concentration.

$$T_j = 10^{q_j} x_j. \tag{8}$$

Identical constructs share conversions across experiments. However, because some constructs exhibit meaningfully different expression efficiencies at the same transfected concentration, we allow the relation between protein and marker to differ across some constructs. The three designated mCherry groups are allowed to span at most fivefold pairwise. The designated Halo, iRFP and BFP groups are each allowed to vary within tenfold of the common reference. We express affinities and concentrations in units of the cognate DNA dissociation constant of ZF129. As a result, most concentration units are represented in relation to ZF129’s standard unit.

Because most of the response curve cannot be observed as a monomer, we use these fluorescence conversions to estimate the affinity of monomers through a calibrated conversion from the observed dose response curve as part of the complex. This was calibrated using a simpler four-site Gcn4–VP48 reporter, which has the advantage of being monotonic in growth, unlike scaffolded activators. This allows cleaner identification of inflection and saturation points, and quantification of the cooperativity provided by the binding complex when compared to the monomeric response. To understand how this conversion would differ between a Gcn4 dimerized activator and a cofactor-driven activator, we compared monomers and complexes of both types to understand their relative dose response curves (**Fig. S9A**). The cofactor-based systems had sharper transitions but required higher concentrations to activate. Importantly, the scaffolded system still approached the saturating occupancy established by the Gcn4 comparison at high concentrations, despite potential squelching from depletion of total available cofactor scaffold.

#### Model fitting scores and experiments

We fitted 44 parameters to 33 positive-weight conditions in six response families (**Figs. 2B,C, 3A,C,D,G,H and S2C,D**). They cover proximal activator copy number, activator distance, binding specificity, activation dose, repression dose and copy number, and reciprocal two-input reporters with their controls.

Each family captures a different principle, and thus contributes once to the objective, with the recorded observation weights applied within the family. A separate calibration component constrains relative DNA affinities and a coiled-coil affinity ratio to empirically grounded values. The loss gives equal weight to errors on log and linear scales. The log term resolves relative changes near baseline, and the linear term weights deviations in response amplitude. For measured output $y$, prediction $\hat{y}$, control-derived positive offset $o$ and fixed training scale $s_y$,

$$l = \frac{1}{2}\left[\frac{\log_{10}(1 + \hat{y}/o) - \log_{10}(1 + y/o)}{0.3}\right]^2 + \frac{1}{2}\left[\frac{\hat{y} - y}{0.3\, s_y}\right]^2. \tag{9}$$

#### Converting promoter activity into feedback dynamics

An additional augmented model extends its parent with a shared ceiling on the combined activation weight and local interactions between bound factors. These adjustments were phenomenological additions that better predicted performance with many binding sites, but were not mechanistically supported by the core set of experiments. Additional training data included in this fit comprised dense-site arrays, repression series with additional competing activators, and four-input reporters. We apply this augmented model to dynamic simulations for its better prediction of performance with many regulators bound.

Equilibrium measurements give a promoter’s rate for specified protein inputs. To predict a feedback trajectory, we also specify protein production, loss, cofactor concentrations, and the signal schedule. Let $x_i$ be abundance in display units, $u$ the concentration per display unit, $\alpha$ the production conversion and $\gamma$ the loss rate. With cofactor pools $S$ and schedule $g(t)$, the same promoter rate is evaluated as abundance changes.

$$\frac{\mathrm{d}x_i}{\mathrm{d}t} = \frac{\alpha}{u} r_i(ux, g(t); S) - \gamma x_i. \tag{10}$$

For each circuit we allowed small variation in production conversion, protein loss rate, and cofactor concentrations, as these parameters were not identifiable by experimental data. Signal-dependent cofactors use the same binding rules as their corresponding direct cofactors, with distinct DNA recognition and loss rates that depend on the stabilizing signal. **Fig. 5B** measures the abundance of four expression states at day seven. It supplies neither a kinetic time course nor an estimate of the production-to-loss ratio.

#### Supplementary discussion of model choices, natural implications, and dynamic strategies

##### Activators combine through combined stabilization of an active microenvironment

We experimentally observed that activators combined multiplicatively, to a saturation point, in a position-dependent fashion (**Fig. 3A,C**). We considered many mechanisms that could produce this particular result. We first asked what interaction could drive the saturating multiplicative increase when combining two activators. Recent work demonstrates that TF-TF interactions and nucleosomal exclusion could be sufficient to explain this effect (Schaepe et al. 2026; Mirny 2010; Rajkumar et al. 2013; Sönmezer et al. 2021). However, these “occupancy” models cannot explain the expression increase observed in reporters with additional activator binding sites that persists at saturating concentration of TFs (**Fig. S3D,E**). As a result, we selected the “microenvironment stabilization” model in which additional activation domains each contribute stabilizing energy towards the actively transcribing state. This does not rule out the existence of a TF-TF interaction, but rather emphasizes that the ability for two activators to provide additive stabilizing energy is necessary to explain the observed results. Further, this model provides an indirect mechanism by which two TFs can mutually stabilize each other through the transcriptional microenvironment. Specifically, an activator stabilizing an active transcriptional microenvironment makes additional activators present bind with greater effective weight. Such an effect is consistent with the concept of activators recruiting rapidly exchanging condensates of cofactors, in which activators may not directly bind each other while still stabilizing a productive assembly (Chong et al. 2018; Cho et al. 2018; Zhou et al. 2025). This provides a partial shift in the dose response curves for activators, which is notably absent from repressors, reflecting their differing recruitment mechanisms (**Fig. S3E,H**).

To understand if this activating microenvironment was a single common state (Buchler et al. 2003; Bintu et al. 2005)—such as polymerase binding—or if each activator stabilized its own unique environment (Sikorski et al. 2012; Trojanowski et al. 2022; Li et al. 2003; Cho et al. 2018; Mir et al. 2018; Harden et al. 2023; Ludwig et al. 2023; Chong et al. 2018; Scholes et al. 2017), we compared the binding site saturation points of activators of varying strengths. The strongest activator, VPR, was able to activate $>10$-fold beyond the saturation point of NFZ, demonstrating that these activators stabilize distinct transcriptional states of differing efficacy (**Fig. 3A**).

The sharp decay in activation (**Fig. 3A**) fitted to $\lambda = 64.2\,\text{bp}$ was surprising given that many natural activators can function over distances of thousands of bases, even in “proximal” enhancers (Fulco et al. 2019; Lettice et al. 2014; Sagai et al. 2005; Ng et al. 2018; Mohana et al. 2023; Montavon et al. 2011; Bower et al. 2025). This suggests that our data expose a specific mechanism which is uncommon in natural systems, likely due to the absence of any sort of looping assistance. Fitting this distance decay independently for each effector without the influence of later experiments predicts longer decay constants in base pairs ($\lambda_{\text{VP48}} = 174.8$, $\lambda_{\text{NFZ}} = 132.1$, $\lambda_{\text{VPR}} = 118.5$) (**Fig. S3A**), but it is not sufficient to explain the long ranges of natural systems.

The observed decay in activation as a function of the distance between the activation domain and the core promoter could be explained by multiple possible mechanisms. These mechanisms differ in which factor decays as a function of distance. In the model highlighted in this paper, the term defining how strongly the activator stabilizes the activating microenvironment ($\omega_{\oplus}$) is the term subject to distance-based decay. This decay mechanism would reflect something akin to a loss of tethering efficiency when attempting to mutually stabilize two DNA-bound domains over greater distance through mediating cofactor contact. Such a mechanism is directly observed at a smaller distance scale in the scaffolding cofactor coupling distance (**Fig. 2E**) for which greater spacing between the TF and cofactor binding sites weakens their cooperativity. However, the model struggles to discriminate between this explanation, and an alternative where what decays is the maximum activity that is stabilized by the collection of states. This difference is insignificant for the type of combinatorial logic highlighted in the paper, but is relevant for using position to fine-tune responses with multiple inputs. Future work will look to describe whether the decay is a group positional term, defined independently at each binding site, or a function of only the most proximal binding site.

##### Activators and repressors compete directly

We again consulted our model to understand the mechanistic implications of the observed regulatory interactions between activators and repressors. Hierarchical dominance would dictate that repressors shut down the promoter regardless of activator presence, and predicts that repressive fold change is strictly a function of repressor occupancy (**Fig. S3F**, left) (Gjaltema et al. 2020; Amabile et al. 2016; Qiao et al. 2016; Ying et al. 2015). Direct competition would dictate that repressors work to destabilize the microenvironment that activators stabilize (Kulkarni and Arnosti 2005; Li and Arnosti 2011; Bintu et al. 2016), and predicts that activity shuts off ratiometrically (**Fig. S3F**, right). Our results demonstrate that a fixed number of repressors lose potency when paired with an increased number of activators, making direct competition the most compatible mechanism (**Fig. S3G**). These observations are reproduced in the model by making repressors function as inverse activators, in which the product of the fractional repressor coefficients is applied to each state.

##### The relative positions of activators and repressors are likely impacted by sterics

Experimental variation of activator and repressor positions relative to the core promoter and one another revealed a significant difference between activator-proximal and repressor-proximal constructs (**Fig. S3I**). A majority of this observed positional effect can be accounted for by the activation decay defined in earlier sections. However, a modest relative positional effect was observed between effectors, in which repressors could more completely repress activators when placed between the activator and core promoter, even when activator position remained fixed (**Fig. S3C**). Interestingly, a similar effect is observed when recruiting a complex carrying no repressor domain, with this neutral complex going from activating $\sim 2$-fold to repressing $\sim 2$-fold when moved from distal to proximal relative to the activation domain. This steric effect is one of the minor effects excluded from the model for simplicity and to avoid overfitting, as the exact mechanism appeared independent from the KRAB-associated mechanism and would require further study to implement predictively.

##### Transcription factor orthogonality and scaling

A main limitation to MultiReg’s experimental demonstrations of logic was the lack of orthogonality observed between synthetic binding domains. **Fig. S6B** shows that most TFs are capable of binding to one or more off-target binding sites when part of a partially matching complex. This challenge is much more rigorous than the testing of monomeric or even homodimeric orthogonality, for which many of these transcription factors appear entirely orthogonal. The de novo design of improved orthogonal binders with this in mind would significantly improve the programmability of the current logic functions. Alternatively, one could imagine using larger sets of transcription factors and using the emergent interaction properties that come from these competitive binding interactions. The prevalence of crosstalk even in a designed set of binders selected for orthogonality suggests this may already be the case in natural systems (Lambert et al. 2018).

##### Contextual regulation provides synergistic expansion of expressivity

We computationally demonstrate that MultiReg’s contextual design is capable of pairing with three additional principles (basal activation, conjunctive thresholding, and the combining of multiple distinct promoters) to produce enormous regulatory flexibility. However, an accounting of the expressivity of any individual combination of these principles demonstrates that the logical expansion is synergistic only when combined with MultiReg’s contextual strategy. The effects of MultiReg’s essential ability to allow each input to either activate or repress appear modest at first. Naively, it increases the number of accessible four-input functions from 16 with fixed regulatory sign to 66 with contextual regulatory sign (**Methods**). This suggests that the principle-based extensions carry the majority of remaining combinations. However, in the absence of contextual regulation, all three collectively support only 168 out of 65,536 functions. This means that contextual regulatory sign provides a 4x advantage alone, while the other principles together provide 10.5x. However, to reach the computationally derived 34,716 accessible response patterns represents a staggering 2170x improvement. This result highlights the synergy that emerges from using a generalizable grammar that can program response patterns in which the same input both activates and represses different genes within the same cell. The ability to combine simpler logic functions is by far the most significant source of regulatory flexibility as the number of inputs increases, but is only valuable if expression is encoded in parallel in *cis* rather than globally at the protein level.

##### Generalized state machine framework

The main text describes a strategy for modifying the regulation of state-defining TFs through the introduction of combinatorial logic modules. This is an efficient strategy for using a minimal set of synthetic constructs to create dynamic programs, but it requires the use of more complex, potentially fragile regulatory logic at every single promoter. Additionally, because each gene encodes its logic on a single construct, it cannot be adapted to additional states which were not included at the time of initial engineering. However, MultiReg is uniquely capable of regulating many genes in different ways. This suggests that most synthetic applications relying on MultiReg will already implement many simultaneous genes, making the cost of using additional genes insignificant. As a result, we devised an alternative, generalized, framework capable of building modular, extensible dynamic programs using simpler parts in exchange for additional components.

In this general design, input factors have no capacity to regulate each other, but rather carry universal control sites through which signal-dependent transition factors can regulate them (**Fig. S8A**). Here, as in the main text design, we consider a signal which stabilizes a protein that would otherwise be degraded (Banaszynski et al. 2006; Yun et al. 2024; Iwamoto et al. 2010). These transition factors specify which signal they respond to, what input they regulate, and whether that regulation is activating or repressive. As a result, a single universal cell line could serve as the basis for nearly any dynamic trajectory (**Fig. S8B**). Traditional MultiReg promoter designs control the activity of these transition factors, representing a modular system where the promoter region establishes what cell type a transition applies to, and the expressed gene defines the transition vector. Transition factors are reciprocal to the state inputs in that they are exclusively regulated by state inputs, meaning all new transition rules are mutually compatible with one another.

A simple demonstration of this modular redesign is to build a two-dimensional transition circuit in opposite directions by adding just two promoter regions to the core generalized set of multistable drivers. An $\mathrm{A} \rightarrow \mathrm{AB} \rightarrow \mathrm{B}$ program requires two cassettes. The first makes the A NOT B state respond to signal 1 by activating B. The second makes the presence of B respond to signal 2 by repressing A (**Fig. S8C**). The exact opposite of this can produce the inverse $\mathrm{B} \rightarrow \mathrm{AB} \rightarrow \mathrm{A}$ without changing the underlying multistability drivers (**Fig. S8D**). These general designs can further produce both the binary fate tree (2 promoters) and the temporal competence circuit (3 promoters) using exclusively functions that have already been demonstrated to work experimentally (**Fig. S8E,F**). The combination of modular extensibility and individual genetic element simplicity makes this generalized system ideal for the practical engineering of a wide range of regulatory patterns from a universal MultiReg progenitor.

#### Molecular parameter estimates

Table 1 compares the primary fit (64.2 bp) with the earlier fit (90 bp) used for Fig. 4G. Dissociation constants and effective local concentrations are in units of the cognate ZF129 DNA dissociation constant. Machinery weights and recruitment gains are dimensionless. Conditional transcription rates are in units of mean empty-promoter output.

**Table 1. Molecular parameters for the equilibrium model**

| Molecular quantity | Equation symbol | Primary fit (64.2 bp) | | Earlier fit (90 bp) | |
| --- | --- | --- | --- | --- | --- |
| | | **Model** | **Expanded model** | **Model** | **Expanded model** |
| ZF129 DNA dissociation constant | $K_{129}$ | 1 | 1 | 1 | 1 |
| ZF21 DNA dissociation constant | $K_{21}$ | 1.523 | 2.246 | 1.555 | 1.737 |
| ZF93 DNA dissociation constant | $K_{93}$ | 1.504 | 1.129 | 1.554 | 1.091 |
| ZF92 DNA dissociation constant | $K_{92}$ | 3.816 | 3.598 | 3.815 | 3.186 |
| ZF37 DNA dissociation constant | $K_{37}$ | 0.2673 | 0.2654 | 0.2624 | 0.2701 |
| Bcr DNA dissociation constant | $K_{\mathrm{Bcr}}$ | 4.52 | 4.569 | 4.514 | 4.645 |
| Coil dissociation, p5:p6 | $K_{p,56}$ | 0.1535 | 0.1535 | 0.1156 | 0.1156 |
| Coil dissociation, p3:p4 | $K_{p,34}$ | 0.04742 | 0.04742 | 0.0315 | 0.0315 |
| Coil dissociation, GCN4 | $K_{p,\mathrm{GCN4}}$ | 0.007604 | 0.007604 | 0.006052 | 0.006052 |
| Coil dissociation, p1:p2 | $K_{p,12}$ | 0.1423 | 0.1423 | 0.09449 | 0.09449 |
| Scaffold tether, p6:p4 / p1:p2 | $J_{\mathrm{scaffold}}$ | 3031 | 3031 | 3113 | 3113 |
| Fusion tether, p5:p6 | $J_{\mathrm{fusion}}$ | 7447 | 7447 | 7928 | 7928 |
| GCN4 gap tether | $J_{\mathrm{GCN4}}$ | $9.995 \times 10^{7}$ | $9.995 \times 10^{7}$ | $9.995 \times 10^{7}$ | $9.995 \times 10^{7}$ |
| Effective mismatch penalty | $\delta$ | 3031 | 3031 | 3113 | 3113 |
| Basal machinery weight | $M_0$ | 0.0146 | 0.0146 | 0.01939 | 0.01939 |
| Basal state rate | $\beta_0$ | 69.5 | 69.5 | 52.57 | 52.57 |
| Activation-distance length (bp) | $\lambda$ | 64.2 | 64.2 | 90 | 90 |
| NFZ zero-distance gain | $\omega_{\mathrm{NFZ}}$ | 257.5 | 251.8 | 95.63 | 102.1 |
| NFZ productive state rate | $\beta_{\mathrm{NFZ}}$ | 255.7 | 255.7 | 261.6 | 261.6 |
| NFZ productive machinery weight | $M_{\oplus}$ | 0.0007041 | 0.0007041 | 0.0017 | 0.0017 |
| NFZ long-distance residual | $\Lambda_{\mathrm{NFZ}}$ | 0.005483 | 0.005483 | 0.006327 | 0.006327 |
| VP48 zero-distance gain | $\omega_{\mathrm{VP48}}$ | 80.93 | 80.42 | 18.74 | 21.87 |
| VP48 productive state rate | $\beta_{\mathrm{VP48}}$ | 69.5 | 69.5 | 69.4 | 69.4 |
| VP48 productive machinery weight | $M_{\oplus}$ | 0.03526 | 0.03526 | 0.03359 | 0.03359 |
| VP48 long-distance residual | $\Lambda_{\mathrm{VP48}}$ | $7.123 \times 10^{-5}$ | $7.123 \times 10^{-5}$ | $1.437 \times 10^{-7}$ | $1.437 \times 10^{-7}$ |
| VPR zero-distance gain | $\omega_{\mathrm{VPR}}$ | 165.6 | 166.9 | 40.12 | 47.59 |
| VPR productive state rate | $\beta_{\mathrm{VPR}}$ | 3,172 | 3,172 | 3,175 | 3,175 |
| VPR productive machinery weight | $M_{\oplus}$ | 0.01016 | 0.01016 | 0.01088 | 0.01088 |
| VPR long-distance residual | $\Lambda_{\mathrm{VPR}}$ | $4.391 \times 10^{-21}$ | $4.391 \times 10^{-21}$ | $2.336 \times 10^{-21}$ | $2.336 \times 10^{-21}$ |
| KRAB weight fraction with NFZ | $\omega_{\ominus,\mathrm{NFZ}}$ | 0.2171 | 0.2038 | 0.2537 | 0.2658 |
| KRAB weight fraction with VP48 | $\omega_{\ominus,\mathrm{VP48}}$ | 0.3887 | 0.3896 | 0.3875 | 0.3874 |

#### Fig. S1. Measuring the strength and cooperativity of MultiReg complexes

**A** *Activation assay scoring breakdown and comparison*

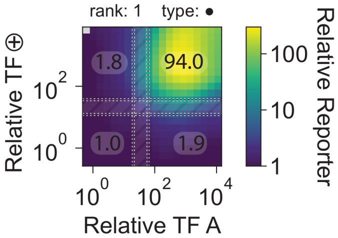



Activation Score

$$\log_2(94.0) = 6.56$$

Cooperativity Score

$$1 - \frac{\log_2(1.9)}{\log_2(94.0)} = 0.86$$

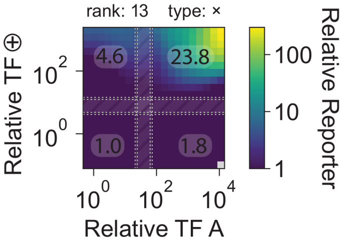



Activation Score

$$\log_2(23.8) = 4.57$$

Cooperativity Score

$$1 - \frac{\log_2(4.6)}{\log_2(23.8)} = 0.52$$

**B** *Repression assay scoring breakdown and comparison*

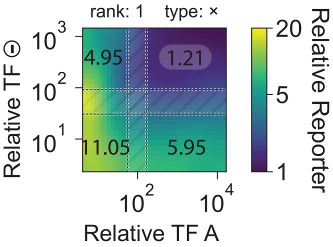



Repression Score

$$\log_2\left(\frac{11.05}{1.21}\right) = 3.19$$

Cooperativity Score

$$1 - \frac{1.16}{3.19} = 0.64$$

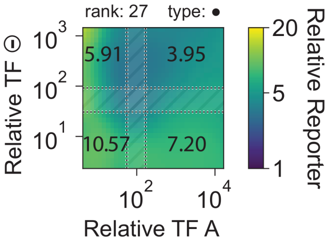



Repression Score

$$\log_2\left(\frac{10.57}{3.95}\right) = 1.42$$

Cooperativity Score

$$1 - \frac{0.84}{1.42} = 0.41$$

**C** *Full experimental outcomes in activator score order*

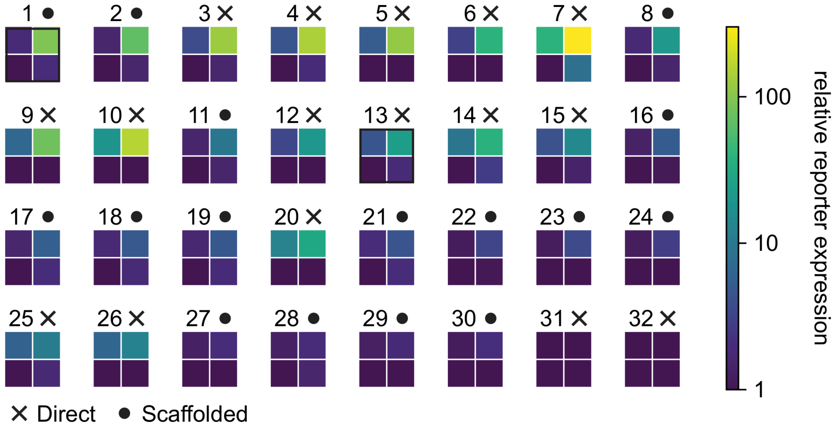

#### Fig. S1. Measuring the strength and cooperativity of MultiReg complexes

**D** *Full experimental outcomes in repressor score order*

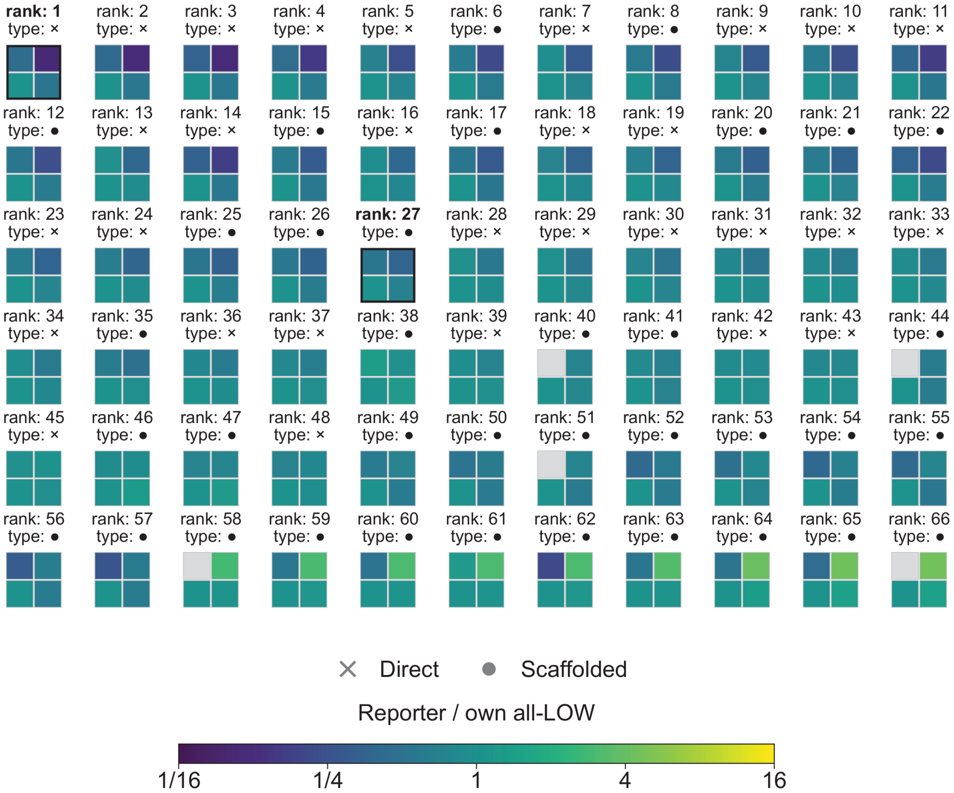



**(A)** An example breakdown of the 1st ranking design and the 13th ranking design in the activator optimization set. Lines indicate 2d gating of cells into high and low quadrants for the input and cofactor TFs. Numbers indicate the geometric mean expression for cells in that group. Cells in the hatched zones were not included in any group. Equations show how each score is calculated from these values. The activation score is the $\log_2$ fold increase. Cooperativity measures the fraction of this score beyond the stronger single-component effect. Designs with a dot for their type use a scaffolding cofactor. Designs with a cross for their type use a direct cofactor.

**(B)** An example breakdown of the 1st and 27th ranking designs in the repressor optimization set. The displayed plot is the activity of reporters that received activator proteins. 2d gating breaks into four quadrants as above. Equations to the right show how these values produce the scores associated with each set of components. The $\log_2$ ratio of these values gives a repression score of 3.19. We calculated cooperativity as in (A), using the decrease in expression instead of the increase.

**(C, D)** Each square shows reporter expression in the four input groups for one of 32 activator designs (C) or 66 repressor designs (D). Color gives relative reporter expression for each design. We ranked designs by the product of strength and cooperativity. Circles mark scaffolded complexes and crosses mark direct complexes. The last two activator designs had nonpositive signals after background subtraction in the both-LOW group and could not be scored. Gray quadrants in (D) indicate missing conditions.

#### Fig. S2. Domain order, partner specificity and site spacing shape activation by MultiReg complexes

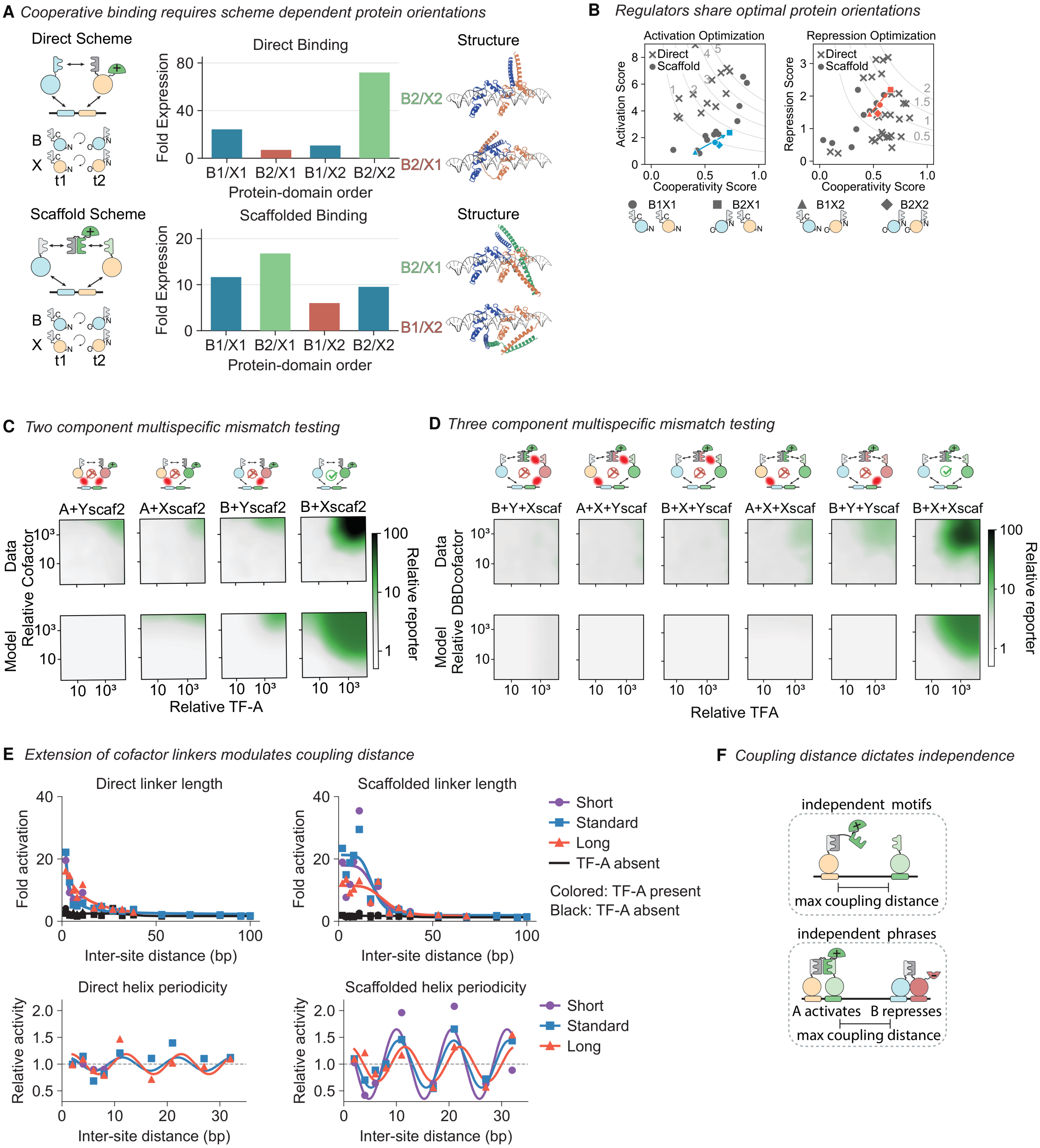



**(A)** Impacts of protein domain orientation are shown for both direct and scaffolded cofactor designs. We varied the order of the DNA-binding and interaction domains in each partner. Different arrangements gave the strongest activation for direct and scaffolded complexes. Bars show measured activation. Structures show AlphaFold 3 predictions for selected complexes bound to DNA.

**(B)** Plots show the score positions for the activation screen (left) and repression screen (right) when holding all parameters constant besides DNA-binding-domain orientation. Orientations associated with each shape are in the legend below.

**(C, D)** Heatmaps show the activation of reporters in response to inputs and cofactors that either completely match or have partial off-target recognition of the binding site. Each column shows measured reporter expression (top) and the model prediction (bottom) as a function of TF and DNA-binding cofactor levels. Activation was strongest when all components matched.

**(E)** Coupling distance was measured for both direct (left) and scaffolded (right) cofactors when varying the length of the flexible linker on the cofactor domain. Individual points show the activity of a reporter design with a given intersite distance between cofactor and TF binding site. Upper plots show activation with TF-A present (colors) or absent (black). Lower plots show activation divided by the fitted distance dependence for each linker.

**(F)** A schematic showing how spacing can separate two binding sites into independent motifs (top) or two pairs of regulatory motifs into independent phrases (bottom).

#### Fig. S3. Motif position, copy number and order tune activation and repression

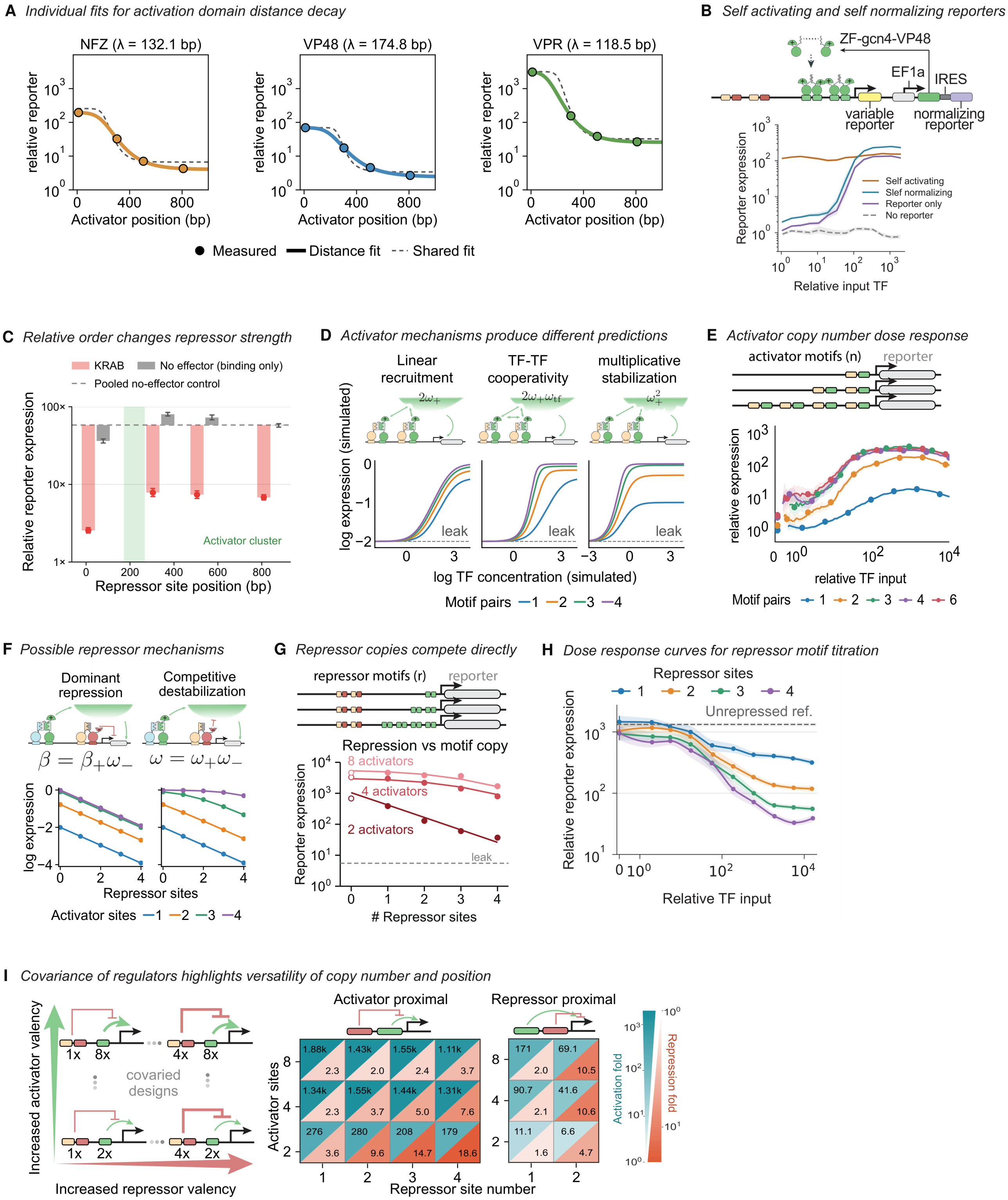



**(A)** The plots compare two fits to the decline in activation with distance from the core promoter (**Fig. 3A**). Curves fit to the individual plots (solid) give decay lengths of 132.1 bp for NFZ, 174.8 bp for VP48 and 118.5 bp for VPR. The joint model fit used throughout the paper (dashed) shares a single 64.2-bp decay length.

#### Fig. S3 (continued)

**(B)** Dose–response curves compare three reporters as the level of separately supplied BcrZF–GCN4–VP48 increases. The self-activating reporter (orange) also encodes the same activator on its plasmid (schematic). Its expression stayed high throughout the titration. Curves show median mCitrine/BFP in each input bin relative to the no-reporter control (dashed line).

**(C)** Bars show magnitude of expression change for four positions of the repressor motifs relative to a fixed cluster of activator sites (position on DNA in green). The dashed line marks the pooled no-effector control. Expression was lowest when repressor motifs lay between the cluster and the core promoter. Mean expression at proximal position was 2.87x below the three distal values with KRAB (red) and 1.93x below the equivalent no-effector complex even in the absence of a repressor (gray). Error bars show 95% bootstrap confidence intervals within wells.

**(D)** Simulated dose–response curves compare three mechanisms of activation by multiple motifs. From left to right, the models assume linear recruitment, cooperative TF binding or multiplicative stabilization of the active promoter state. Colors indicate motif number.

**(E)** Measured dose–response curves show relative activation by NFZ for reporters with one, two, three, four or six motifs. Shading shows pointwise 95% bootstrap confidence intervals within wells.

**(F)** Simulated curves show how a promoter responds to additional repressor sites under dominant repression (left) and competitive destabilization (right). In the competitive model, promoters with more activator sites are less sensitive to repression.

**(G)** Reporter expression is plotted against the number of repressor motifs for promoters with two, four or eight activator sites. The dashed line marks basal expression. Filled circles show measurements and curves show model predictions. Open circles give estimates for zero repressor motifs, calculated as 0.448 times the both-LOW mean for the corresponding one-motif reporter.

**(H)** Dose–response curves show repression of a reporter with two activator sites and one to four repressor motifs. The dashed line gives expression of the one-motif reporter at low TF and high KRAB cofactor levels. Shading is as in (E).

**(I)** Each split square shows fold activation (upper left) and fold repression (lower right) for one promoter. Activator sites lie closer to the core promoter in the left matrix and repressor motifs lie closer in the right. At 30 h, we measured expression with both repressor components LOW. Dividing this value by basal expression for the same site order gives fold activation. Dividing it by expression with both components HIGH on the same reporter gives fold repression.

#### Fig. S4. Integrated and transient reporters retain input specificity

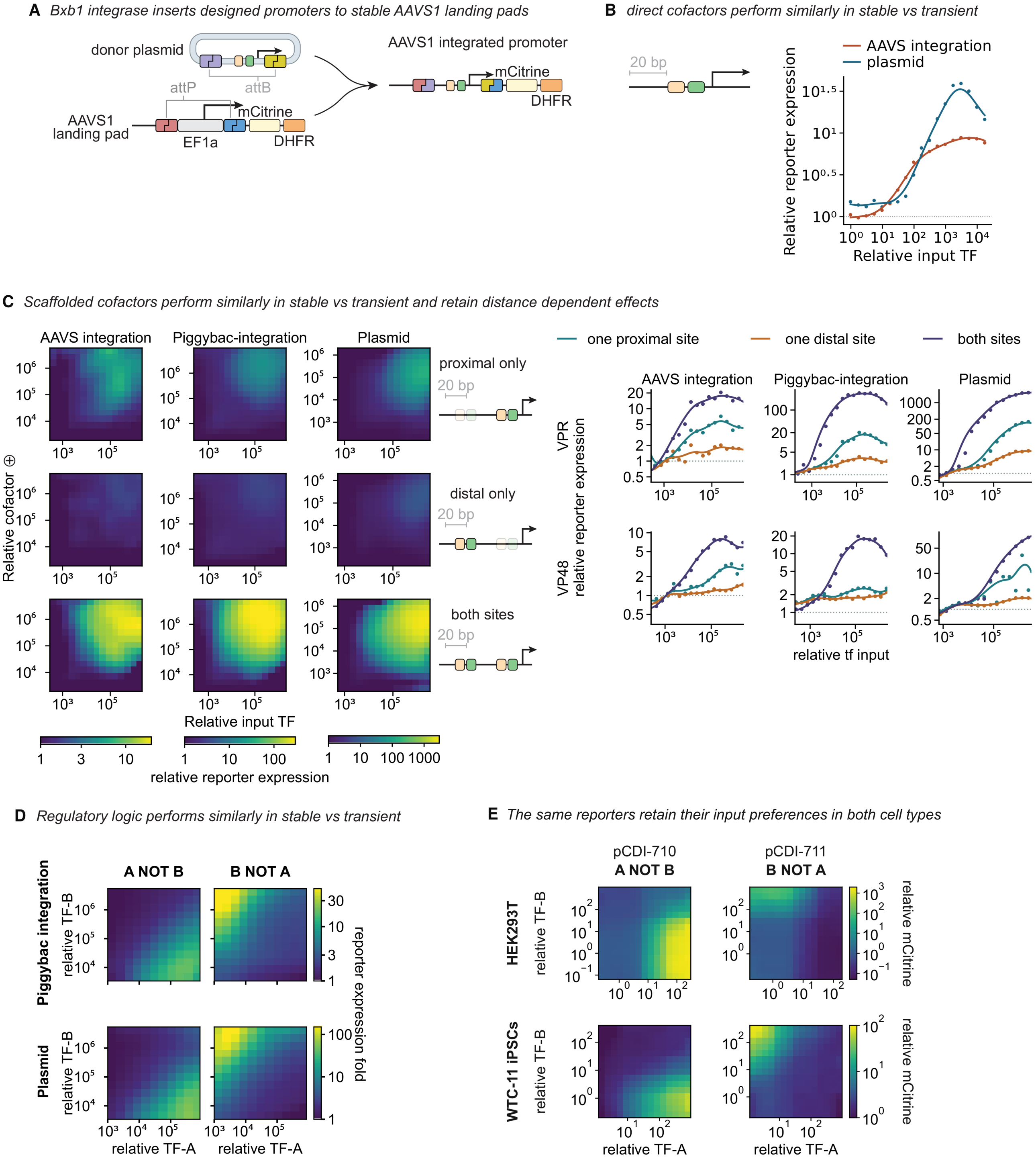


**(A)** The schematic shows how Bxb1 integrase replaces the constitutive EF1α promoter at the AAVS1 landing pad with a designed promoter driving mCitrine.

**(B)** Dose–response curves compare activation of the same promoter integrated at AAVS1 (red) or carried on a plasmid (blue). The direct cofactor activated both reporters, with a larger peak response on the plasmid.

**(C)** Heatmaps compare activation by a proximal motif, a distal motif or both across TF and VPR cofactor levels. Columns show AAVS1 integration, piggyBac integration and transient plasmids, each with its own color scale. Dose–response curves at right show a slice of data with high cofactor expression for VPR and VP48 based cofactors.

**(D)** The A NOT B and B NOT A heatmaps show reciprocal responses after both piggyBac integration (top) and transient transfection (bottom). Each row shares a color scale.

**(E)** Heatmaps compare the same two reporters in HEK293T cells (top) and WTC-11 iPSCs (bottom). In both cell types, pCDI-710 was most active at high A and low B, and pCDI-711 at high B and low A. HEK293T cells stably expressed both TFs and cofactors. The iPSC maps are from Fig. 3G,H. Each row has its own color scale.

### Fig. S5. Predicting promoter activity from the assembly and binding of regulatory complexes

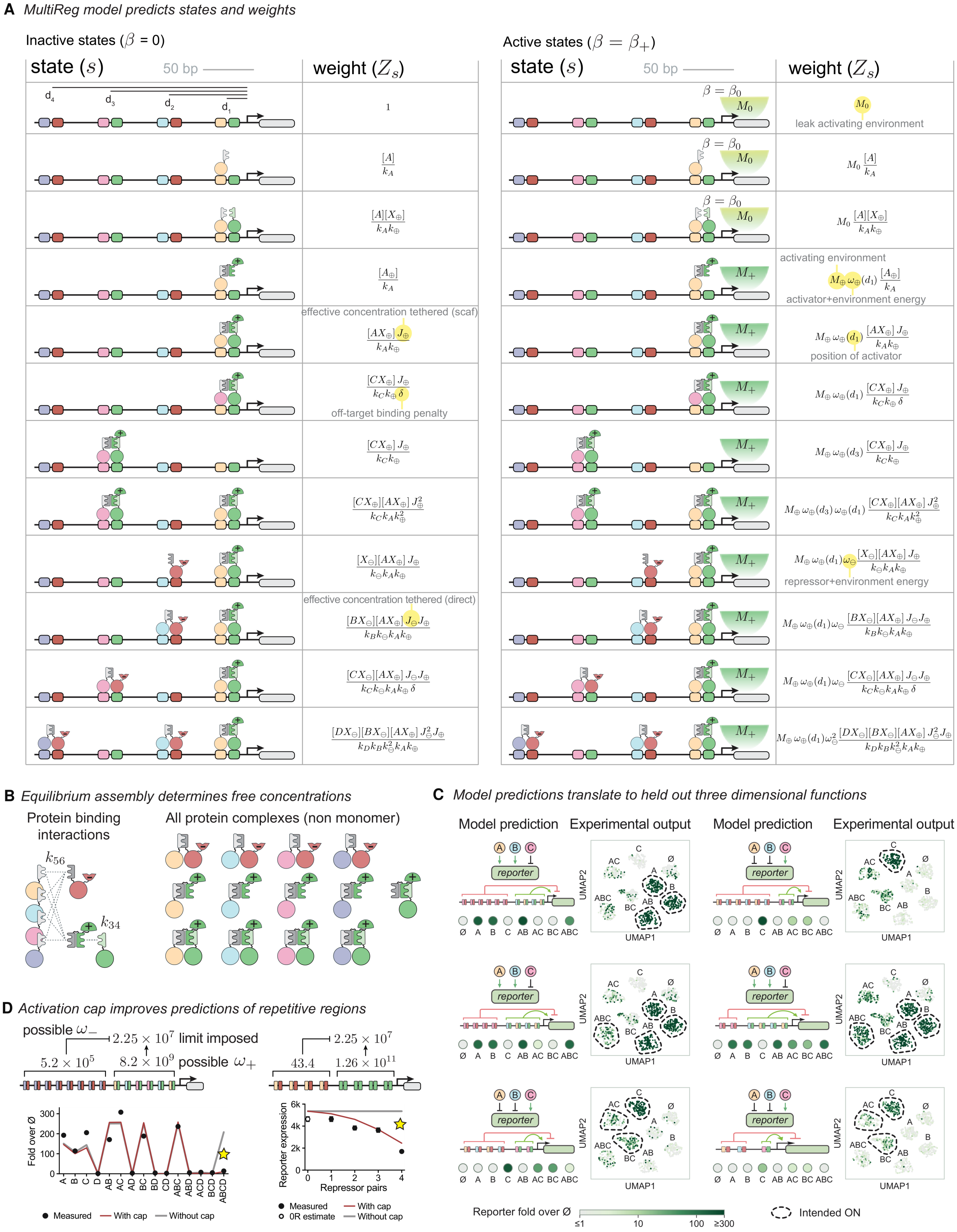

**A** *MultiReg model predicts states and weights*

| Inactive states ($\beta = 0$) | | Active states ($\beta = \beta_+$) | |
| --- | --- | --- | --- |
| state ($s$) 50 bp | weight ($Z_s$) | state ($s$) 50 bp | weight ($Z_s$) |
| $d_4$ $d_3$ $d_2$ $d_1$ | $1$ | $\beta = \beta_0$ $M_0$ | $M_0$ leak activating environment |
| | $\frac{[A]}{k_A}$ | $\beta = \beta_0$ $M_0$ | $M_0 \frac{[A]}{k_A}$ |
| | $\frac{[A][X_\oplus]}{k_A k_\oplus}$ | $\beta = \beta_0$ $M_0$ | $M_0 \frac{[A][X_\oplus]}{k_A k_\oplus}$ |
| | $\frac{[A_\oplus]}{k_A}$ | $M_+$ | activating environment $M_\oplus \, \omega_\oplus(d_1) \frac{[A_\oplus]}{k_A}$ activator+environment energy |
| | effective concentration tethered (scaf) $\frac{[AX_\oplus] \, J_\oplus}{k_A k_\oplus}$ | $M_+$ | $M_\oplus \, \omega_\oplus(d_1) \frac{[AX_\oplus] \, J_\oplus}{k_A k_\oplus}$ position of activator |
| | $\frac{[CX_\oplus] \, J_\oplus}{k_C k_\oplus \, \delta}$ off-target binding penalty | $M_+$ | $M_\oplus \, \omega_\oplus(d_1) \frac{[CX_\oplus] \, J_\oplus}{k_C k_\oplus \, \delta}$ |
| | $\frac{[CX_\oplus] \, J_\oplus}{k_C k_\oplus}$ | $M_+$ | $M_\oplus \, \omega_\oplus(d_3) \frac{[CX_\oplus] \, J_\oplus}{k_C k_\oplus}$ |
| | $\frac{[CX_\oplus][AX_\oplus] \, J_\oplus^2}{k_C k_A k_\oplus^2}$ | $M_+$ | $M_\oplus \, \omega_\oplus(d_3) \, \omega_\oplus(d_1) \frac{[CX_\oplus][AX_\oplus] \, J_\oplus^2}{k_C k_A k_\oplus^2}$ |
| | $\frac{[X_\ominus][AX_\oplus] \, J_\oplus}{k_\ominus k_A k_\oplus}$ | $M_+$ | $M_\oplus \, \omega_\oplus(d_1) \omega_\ominus \frac{[X_\ominus][AX_\oplus] \, J_\oplus}{k_\ominus k_A k_\oplus}$ repressor+environment energy |
| | effective concentration tethered (direct) $\frac{[BX_\ominus][AX_\oplus] \, J_\ominus J_\oplus}{k_B k_\ominus k_A k_\oplus}$ | $M_+$ | $M_\oplus \, \omega_\oplus(d_1) \omega_\ominus \frac{[BX_\ominus][AX_\oplus] \, J_\ominus J_\oplus}{k_B k_\ominus k_A k_\oplus}$ |
| | $\frac{[CX_\ominus][AX_\oplus] \, J_\ominus J_\oplus}{k_C k_\ominus k_A k_\oplus \, \delta}$ | $M_+$ | $M_\oplus \, \omega_\oplus(d_1) \omega_\ominus \frac{[CX_\ominus][AX_\oplus] \, J_\ominus J_\oplus}{k_C k_\ominus k_A k_\oplus \, \delta}$ |
| | $\frac{[DX_\ominus][BX_\ominus][AX_\oplus] \, J_\ominus^2 J_\oplus}{k_D k_B k_\ominus^2 k_A k_\oplus}$ | $M_+$ | $M_\oplus \, \omega_\oplus(d_1) \omega_\ominus^2 \frac{[DX_\ominus][BX_\ominus][AX_\oplus] \, J_\ominus^2 J_\oplus}{k_D k_B k_\ominus^2 k_A k_\oplus}$ |

**B** *Equilibrium assembly determines free concentrations*



**C** *Model predictions translate to held out three dimensional functions*



**D** *Activation cap improves predictions of repetitive regions*

#### Fig. S5 (continued)

**(A)** An illustrative states and weights table shows the statistical weights of silent (left) and transcriptionally active (right) promoter states of increasing complexity. Yellow circles highlight terms that are being introduced for the first time. Basal and activator-recruited states transcribe at different rates. The model weights each rate by the probability of the corresponding state. Full description of parameter usage and how to read the table can be found in **supplementary text**.

**(B)** The diagram shows which TFs and cofactors can bind one another (left) and the complexes they can form in solution (right). Mass action determines the free concentration of each protein and complex available to bind DNA.

**(C)** Each pair of plots compares predicted and measured expression of a three-input reporter across all eight combinations of A, B and C. Circles show predictions from the expanded model (**Methods**). Adjacent maps show 160 cells per combination, grouped by measured TF levels. Color gives expression relative to the no-input state. Dashed outlines mark intended ON states.

**(D)** Red and gray curves compare predictions with and without a ceiling on activation, respectively. Black points show measurements for 15 combinations of four inputs (left) and for increasing numbers of repressor motifs opposite eight activator sites (right). The ceiling reduced overprediction at high activator occupancy and is present in the expanded model (**Methods**). The open circle estimates expression without repressor motifs. Stars highlight the biggest discrepancies.

#### Fig. S6. TF recruitment and binding-site sequence determine reporter responses

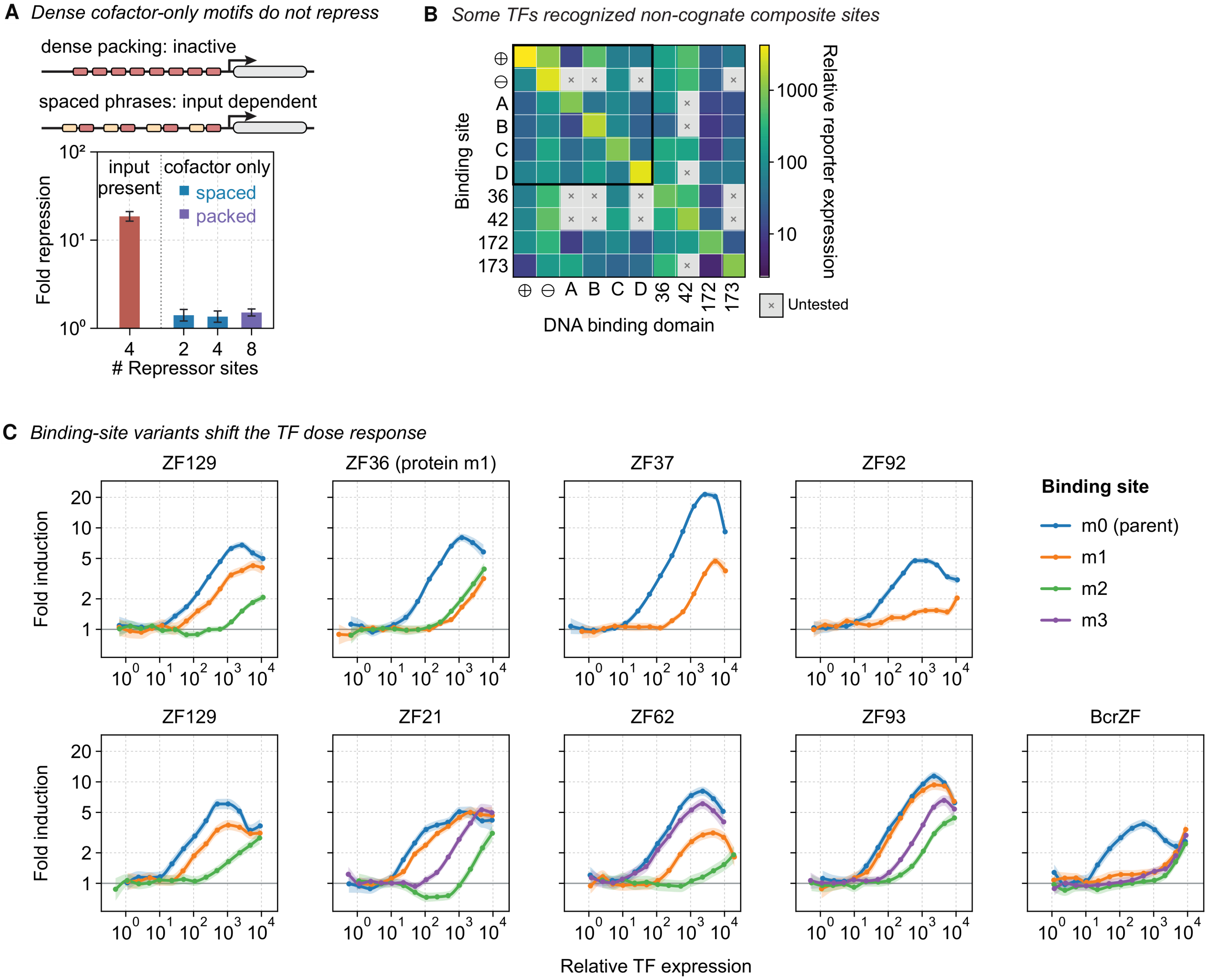


**(A)** Bars compare repression by KRAB at spaced composite motifs and at a dense array of cofactor sites. Error bars show 95% confidence intervals calculated from log expression within wells.

**(B)** The categorical matrix shows reporter expression for each tested pairing of a TF DNA-binding domain (column) and a binding site (row). Off-diagonal activity indicates recognition of a noncognate site. Color gives delivery-corrected expression relative to the same reporter’s no-effector control. Gray squares with crosses mark untested pairs. The black square highlights the main TFs used in the study.

**(C)** Dose–response curves compare each parent binding site (m0) with its sequence variants (m1–m3). The upper-left plot shows the ZF129 series from Fig. 4E over the full measured range. Points give the geometric mean mCitrine/SNAP ratio in each TF bin relative to mCherry-negative cells in the same well. Shading shows pointwise 95% bootstrap confidence intervals within wells.

#### Fig. S7. Identifying four cell states and designing circuits that switch between states

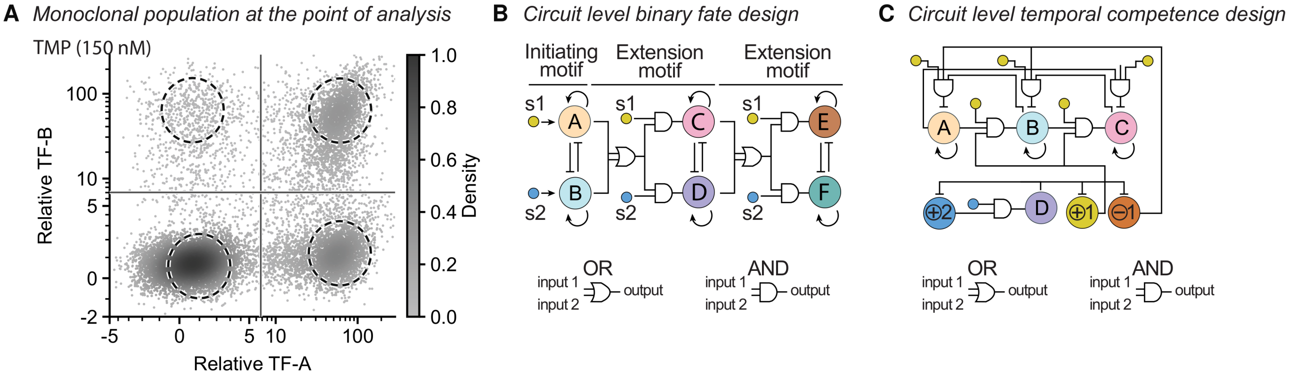


**(A)** The density plot shows the four TF-A and TF-B expression states of clone B6 at 150 nM trimethoprim. Dashed circles define the attractor populations scored in Fig. 5C.

**(B)** The circuit level diagram shows how each element logically interacts to produce the binary fate tree (**Fig. 5D–G**). The pulses select A or B, then C or D and finally E or F. Concave and flat input edges denote OR and AND gates, respectively.

**(C)** The circuit-level diagram shows how each element logically interacts to produce the temporal competence circuit in (**Fig. 5H–K**). Signal 1 advances the cell through states A, B and C. Signal 2 activates D in the state occupied when it arrives. Concave and flat input edges denote OR and AND gates, respectively.

#### Fig. S8. Transition factors specify different state sequences with the same driver promoters

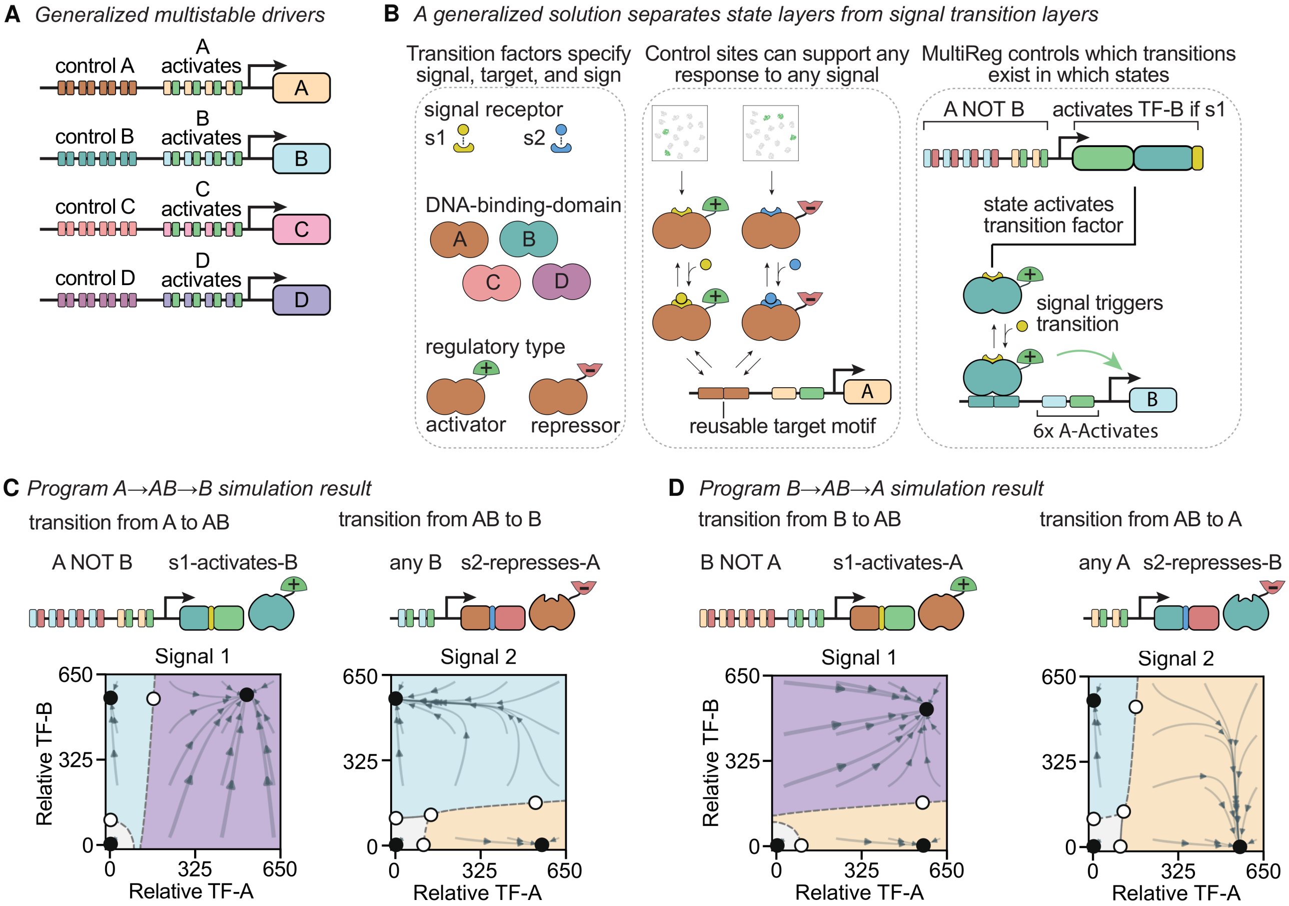

#### Fig. S8. Transition factors specify different state sequences with the same driver promoters

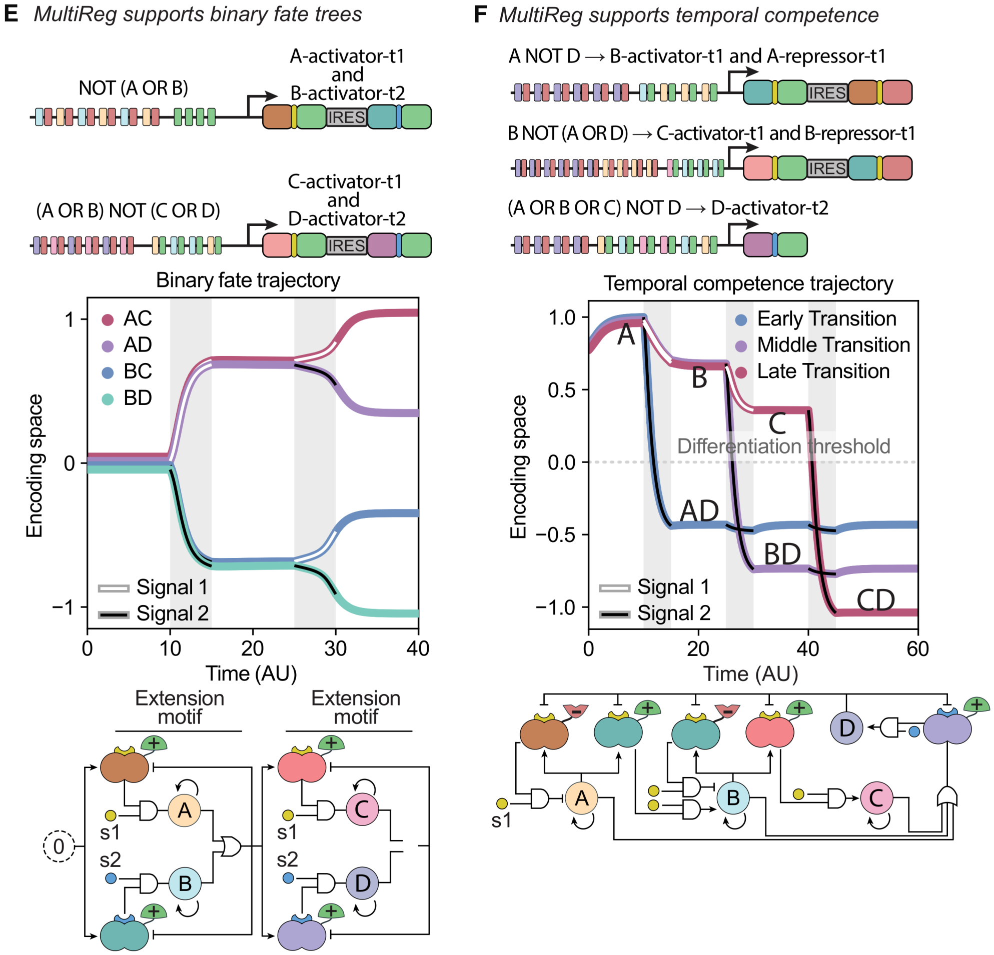


**(A)** The promoter maps show the state-driving designs for the generalized state machine. Two classes of sites regulate each of the four state TFs. One allows the TF to activate its own promoter. The other binds factors that control transitions between states.

**(B)** The schematics show how a transition factor links a signal to a change in cell state. The transition factor’s promoter determines which states it is expressed in. Its protein domains specify the signal, target, and sign of regulation. In the example at right, signal 1 activates B in cells expressing A alone.

**(C, D)** Phase portraits show how MultiReg’s grammar can expand to encompass state machine language. Plots show the phase space in response to the signal. Example transitions from A to AB to B (C) and from B to AB to A (D) show general programmability with a shared set of components. In (C), signal 1 activates B in state A and signal 2 represses A in state AB. Exchanging A and B reverses the sequence in (D). Arrows trace simulated trajectories. Filled and open circles mark stable and unstable fixed points, respectively.

**(E)** Computational simulation of a binary fate tree using the generalized design. Simulated trajectories show how two pulses select one of four terminal states in a binary fate tree. This replicates the functionality in **Figure 5G**.

**(F)** Computational simulation of a temporal competence circuit using the generalized design. The three trajectories show how the timing of signal 2 changes the fate of a simulated cell. Switching from signal 1 to signal 2 early, midway or late leads to AD, BD or CD, respectively. This replicates the functionality in **Figure 5K**.

### Fig. S9. Activator recruitment and competition between reporters

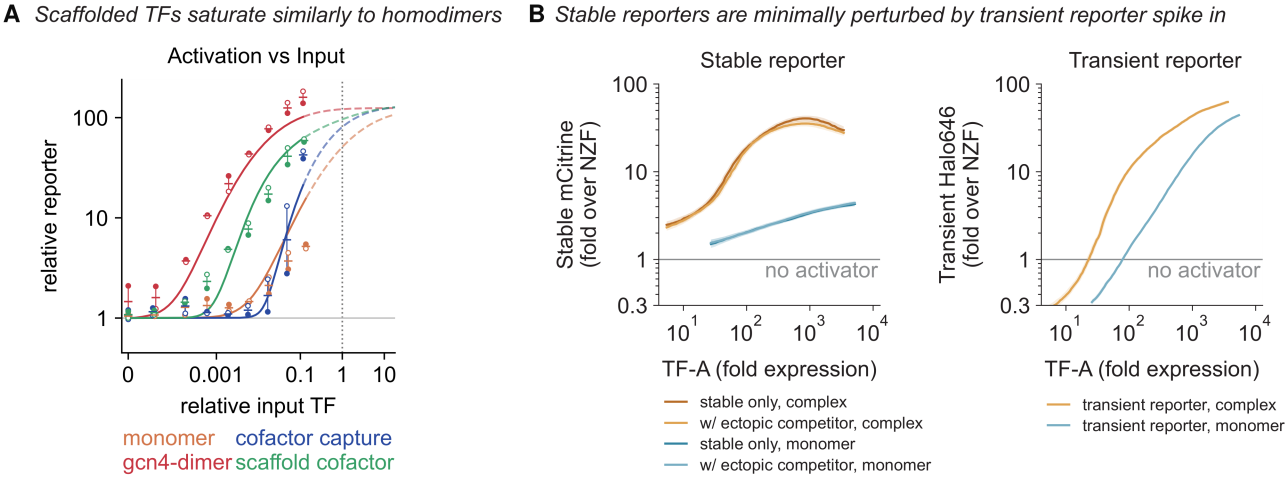



**(A)** Dose–response curves compare four ways of recruiting VP48 to a reporter with six pairs of Bcr sites. The activator binds as a monomer (orange) or a GCN4 dimer (red), or is recruited through a cofactor with one (blue) or two (green) binding handles. Filled and open symbols show separate transfections. Vertical lines connect measurements at matched doses and horizontal ticks give their geometric mean. Solid curves show model predictions over the fitted range and dashed curves show extrapolations.

**(B)** The left plot shows expression of an integrated mCitrine reporter in CHO-HAC-192 cells with and without a transient Halo reporter carrying the same binding sites. The mCitrine curves nearly overlap across most of the TF range. The right plot confirms that the competing reporter was active. Orange and blue curves show smoothed medians for cooperative and monomeric activation, respectively, relative to each reporter’s no-activator control. Shading shows pointwise 95% bootstrap confidence intervals from cells within wells, with one well per condition.
